# Simulation-based inference of a multiscale reversible-electroporation model reveals how population variability shapes atrial cardioversion

**DOI:** 10.64898/2026.11.26.769500

**Authors:** Cristian Barrios Espinosa, Tina Turk, Moritz Linder, Helena Giessler, Vid Jan, Damijan Miklavčič, Axel Loewe, Lea Rems Mahnič

## Abstract

Electrical therapies remain a cornerstone for terminating cardiac arrhythmia, but they are painful, require sedation, and may fail in complex cases. Reversible electroporation, traditionally seen as an unwanted side effect of electrical stimulation, may itself help terminate arrhythmia. However, its dual and potentially proarrhythmic effects remain poorly understood and largely unexplored *in silico*. We therefore developed and calibrated a multiscale computational model of human atrial electroporation using a population-of-models approach.

*In vitro* recordings from rat cardiomyocytes were processed into action potential and calcium transient biomarkers and compared across *control* (no high-voltage pulse), *non-electroporated* (high-voltage pulse, no electroporation signs), and *electroporated* cells. We extended a human atrial cell model with a Goldman–Hodgkin–Katz electroporation leak current, electroporation-induced ion channel damage, and a sarcoplasmic reticulum calcium overload release mechanism, which reproduced the observed calcium oscillations. The model was calibrated across a population of cells using simulation-based inference. The number of pores was the most identifiable parameter, followed by the characteristic pore resealing time and the inward rectifier potassium conductance. The fast sodium, L-type calcium and sodium–calcium exchanger conductances were only weakly identified. Four representative phenotypes were then used in two-dimensional tissue simulations of reentry. Increasing the number of pores slowed the reentry, then terminated it, and finally caused depolarization block, although the doses required varied across phenotypes. Electroporation-induced reduction of conduction velocity either facilitated cardioversion or promoted reentry, depending on the phenotype and the number of pores.

By integrating multiple electroporation mechanisms with population-level calibration, and by translating findings from rat to human and from cell to tissue, this framework provides a mechanistic platform to investigate how electroporation can both terminate and promote arrhythmias. It offers a basis for designing future *in vitro* experiments and electroporation-based approaches for human cardiac electrical therapy.

**Author summary:** Atrial fibrillation, a common irregular heartbeat, is often stopped with electric shocks. These shocks are painful, usually require sedation, and do not always work. They also briefly open pores in heart cell membranes, a process called electroporation. We suspect this may help stop the arrhythmia, but it can also flood cells with calcium and create new risks. Its role in the human heart is unclear, because most experimental evidence comes from animal cells.

We measured how electroporation changes rat heart cells and built a computer model of a human heart cell that reproduces those changes. Because real cells differ from one another, we created many different versions of the model, each matched to the range of measured responses, and used four representative versions to simulate electrical waves in heart tissue. We found that the number of pores mainly determined the outcome, and that the number needed to stop a rotating wave differed between cell types. When we also allowed electroporation to slow electrical conduction, this either helped end the arrhythmia or sustained it. Because the model relies on rat measurements, its clinical use is not yet feasible, but it may help design gentler shocks that use reversible electroporation deliberately.

## Introduction

Cardiac arrhythmias, such as atrial fibrillation (AF) and ventricular fibrillation, represent a major burden on health systems worldwide [1, 2]. Frequent and prolonged arrhythmic episodes are associated with a substantial decline in patients’ quality of life and increased morbidity and mortality [3, 4]. Electrical cardioversion and defibrillation are among the most common methods to acutely terminate such episodes [5]. However, they face key limitations: more complex arrhythmias are harder to terminate and require higher-energy shocks, which are painful and typically demand sedation [6, 7]. Alternatives such as antitachycardia pacing and low-energy antifibrillation pacing aim to terminate arrhythmia with less discomfort, but they often fail against complex arrhythmias [8–11]. Even implantable atrial defibrillators delivering relatively low-energy shocks were never widely adopted, in part because patients tolerated the repeated shocks poorly [12], indicating that shock discomfort remains a barrier even at reduced energies. Together, these limitations motivate the search for more effective and less painful cardioversion and defibrillation strategies.

Once regarded as an undesirable byproduct of electrical therapy, reversible electroporation is now increasingly recognized as a potential contributor to arrhythmia termination [13–15]. Understanding the mechanisms behind it could therefore enable more effective protocols with fewer side effects. Nanosecond pulse protocols are one promising example, since their effect on cardiac membranes depends less on direct field stimulation, and may thus terminate arrhythmia at lower doses and with reduced nerve and muscle activation [16, 17]. Electroporation nonetheless carries risk, since the resulting increase in membrane permeability can lead to potentially proarrhythmic calcium overload and irreversible damage [13, 18]. Elucidating this dual role of electroporation, in both terminating and potentially favoring arrhythmia, could pave the way for safer and more effective electrical therapies.

Several mechanisms by which electroporation may modify arrhythmia behavior have been identified. In rat ventricular cardiomyocytes (CMs), reversible electroporation increases diastolic calcium and calcium transient (CT) amplitude [19]. At the membrane level, molecular dynamics simulations predict that high voltage (HV) pulses not only create membrane pores but also damage ion channels, reducing ionic currents [20, 21]. Electroporation further induces a leak current that depolarizes the resting membrane potential and decreases action potential (AP) amplitude [22, 23], and it can inactivate gap junctions, reducing cell-to-cell coupling [24]. These observations, however, derive largely from *in vitro* studies, often in non-CM cell types, and from animal models. Consequently, the complex interplay of these mechanisms, which shapes arrhythmias at the tissue and organ levels in humans, remains poorly understood.

Computational models offer a powerful way to bridge this gap, integrating knowledge across scales from cell to tissue and from animal to human [25]. To date, this approach has been used to study the role of electroporation in defibrillation, most often by representing the pores’ effect as a leak current [26]. Other established mechanisms, however, remain largely neglected by *in silico* studies, including ion channel damage, gap junction impairment, and altered ion concentrations [27]. A further limitation is that model parameters are typically tuned to reproduce mean responses, discarding the variability present across populations. Capturing both a broader set of mechanisms and this variability could therefore clarify the effects of electrical therapies and how their efficacy might be improved while reducing side effects.

The present study presents a newly developed multiscale model to address these gaps and investigate the role of electroporation in modifying arrhythmia. At the cellular level, a human atrial CM model incorporating not only the leak current but also electroporation-induced changes in ion concentrations and ion channel damage was calibrated against *in vitro* rat data across a population of cells using simulation-based inference. These mechanisms were then scaled up to tissue simulations in representative members of the population, allowing us to assess how reentry was modulated by electrical therapy across phenotypes, as well as the contribution of gap junctional impairment.

## Materials and methods

### In vitro cardiomyocyte experiments

This section describes the *in vitro* cell experiments, followed by the postprocessing, biomarker calculation, and statistical analysis. The experimental preparation is described in full elsewhere [28]. Only the elements needed to interpret the present analysis are given here, with protocol and processing specifics in the Supporting Information. An overview of the whole framework is shown in Fig. 1.

**Fig 1.**
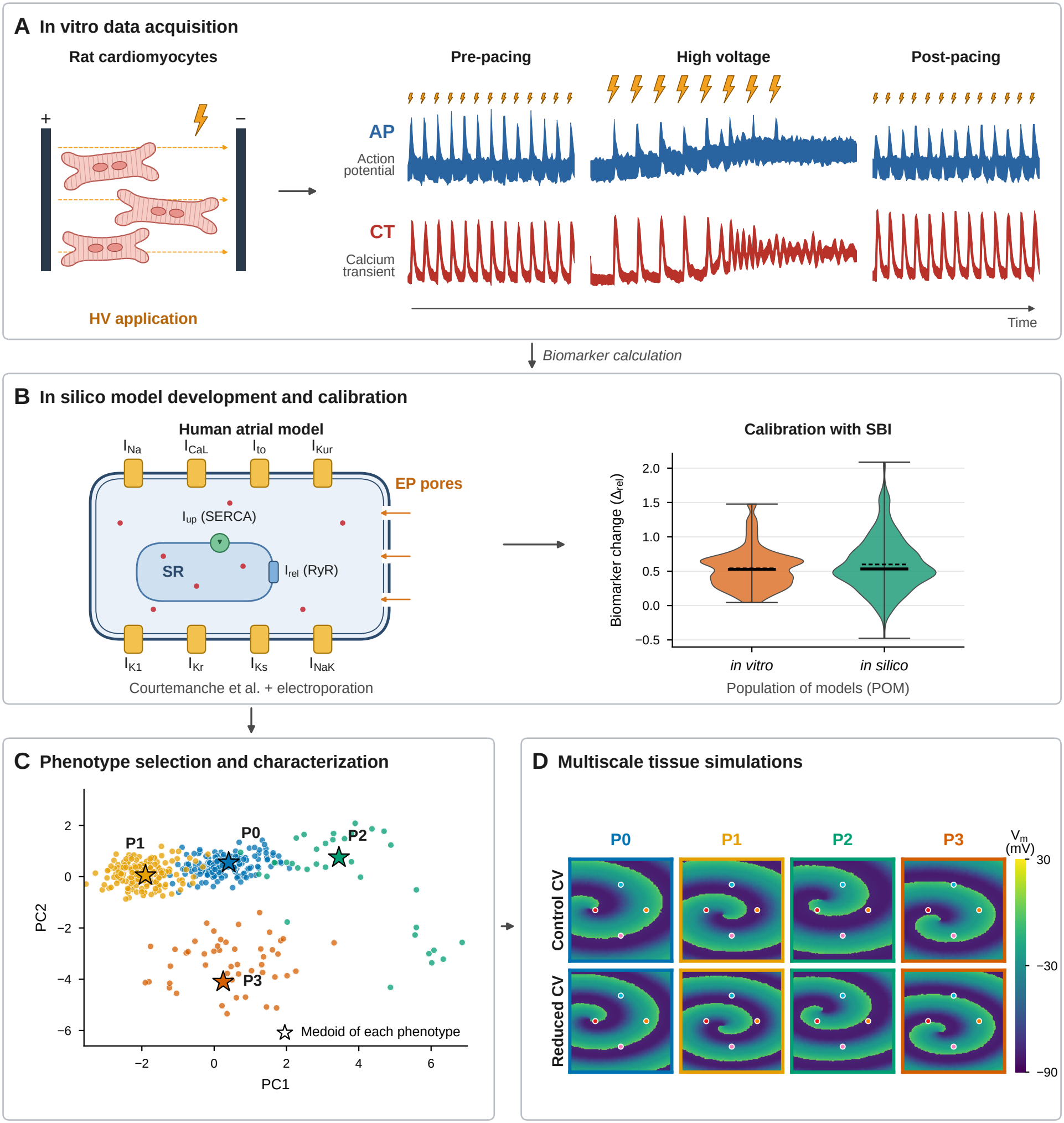
Methodological framework. **(A)** Action potentials (APs) and calcium transients (CTs) of rat cardiomyocytes are recorded optically before (pre-pacing), during and after (post-pacing) high-voltage (HV) pulses, and biomarkers are computed from them. Small and large bolts mark pacing and HV pulses. **(B)** The Courtemanche et al. human atrial model with electroporation pores is calibrated to these biomarkers by simulation-based inference (SBI), yielding a population of models (POM) that matches the *in vitro* data. **(C)** Model responses are projected onto the first three principal components (PC1 and PC2 shown) and clustered into four phenotypes (P0–P3), each represented by its medoid (star). **(D)** Each phenotype is simulated in 2D tissue with a rotor and an HV pulse. conduction velocity (CV) is unchanged (control) or reduced with the number of pores, representing gap-junction impairment. Snapshots show the transmembrane voltage, *V_m_*. Traces in (A) are recordings from one example cell. Panels (B)–(D) are schematic.

#### Experimental setup and protocol

Ventricular CMs were isolated from adult female Wistar rats (250 g to 300 g) and dual-labeled with the voltage-sensitive indicator FluoVolt™ and the Ca^2+^ indicator Rhod-2/AM, allowing simultaneous recording of the AP and the CT from the same cell. The full preparation and imaging setup have been described previously [28].

Each experiment comprised three phases: **pre-pacing**, **HV application**, and **post-pacing**. In pre-pacing, cells were paced with 2 ms biphasic pulses at 8 V, applied across 4-mm-spaced parallel Pt wire electrodes, and 2 Hz for ≈1 min. The electrodes were then switched to an HV generator and one of three pulse protocols was delivered at 1 Hz: a 100 µs protocol, a 2 µs biphasic burst protocol, and a 200 ns burst protocol (full waveform specifications in Appendix S1.1). Each protocol spanned a distinct amplitude range (20 V to 140 V, 120 V to 300 V, and 400 V to 1700 V for the 100 µs, 2 µs and 200 ns protocols, respectively). One cell was recorded at a time, but the high-voltage (HV) pulses delivered by the pulse generators exposed all cells on the coverslip. Cells recorded later had therefore already been exposed to earlier HV applications. Up to 6 cells were recorded per coverslip. The same pulse protocol was used for all recordings on a coverslip. Each measured cell received a single fixed amplitude during its respective recording. Different amplitudes were used for different cells, and control cells received no HV. One minute after HV, the cell was postpaced for 10 to 15 beats with the prepacing stimulus to confirm that it had regained excitability. Before the next cell was recorded, the cells were left for 5 min to recover from potential electroporation [29]. To compare across protocols with different absolute ranges, the applied voltage was expressed as a normalised voltage,

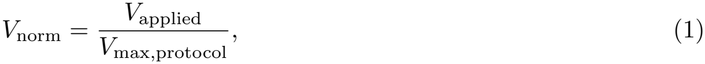

with *V*_max,protocol_ the largest amplitude used for that protocol (140 V, 300 V, 1700 V), mapping every dose onto [0, 1].

#### Ethics statement

No new animal experiments were performed for this study. The *in vitro* data were obtained in a previous study [28], in which all animal procedures followed institutional and European Union guidelines (Directive 2010/63/EU) and the 3R principle, and were approved by the Administration for Food Safety, Veterinary Sector and Plant Protection of the Republic of Slovenia (license no. U34401-13/2021/8).

#### Signal processing and biomarker extraction

Biomarkers were extracted from three distinct phases: pre-pacing, HV application, and post-pacing. The pre-pacing and post-pacing phases were equally processed in two sequential passes to extract per-beat ensemble-averaged biomarkers and their pre-to-post changes. The HV phase was analyzed separately for two optical signatures of electroporation: baseline shift and frequency transition.

### Pre-pacing and post-pacing analysis

The pre-pacing and post-pacing phases were processed identically: detected beats were aligned to the pacing pulses and ensemble-averaged, and biomarkers were extracted from the averaged trace. Baseline (*B*), relative peak (*P*_rel_) and time-to-peak (*T*_peak_) were taken directly, while the repolarization and recovery durations (APD_50_, APD_90_, CTD_50_, CTD_80_) and the calcium upstroke and downstroke velocities were taken after a population-level PCA denoising of the decay and upstroke curves. The full two-pass procedure, with all thresholds and equations, is detailed in Appendix S1.2 and the complete biomarker set is listed in Table 1.

**Table 1.** Summary of extracted biomarkers by channel and processing stage for pre-pacing and post-pacing phases (See Appendix S1.2).

| **Biomarker** | **Definition** | **Processing stage** |
|---|---|---|
| **Voltage (FluoVolt)** |  |  |
| *B<sub>V</sub>* | Baseline fluorescence | Smoothed ensemble average (Pass 1) |
| *P*<sub>rel,*V*</sub> | Relative amplitude | Smoothed ensemble average (Pass 1) |
| *T*<sub>peak,*V*</sub> | Time from stimulus to peak | Smoothed ensemble average (Pass 1) |
| APD<sub>50</sub> | AP duration at 50 % repolarization | PCA-denoised decay curve (Pass 2) |
| APD<sub>90</sub> | AP duration at 90 % repolarization | PCA-denoised decay curve (Pass 2) |
| **Calcium (Rhod-2)** |  |  |
| *B<sub>Ca</sub>* | Baseline fluorescence | Smoothed ensemble average (Pass 1) |
| *P*<sub>rel,*Ca*</sub> | Relative amplitude | Smoothed ensemble average (Pass 1) |
| *T*<sub>peak,*Ca*</sub> | Time from stimulus to peak | Smoothed ensemble average (Pass 1) |
| CTD<sub>50</sub> | CT duration at 50 % recovery | PCA-denoised decay curve (Pass 2) |
| CTD<sub>80</sub> | CT duration at 80 % recovery | PCA-denoised decay curve (Pass 2) |
| *v*<sub>up</sub> | Upstroke velocity (maximum derivative) | PCA-denoised upstroke curve (Pass 2) |
| *v*<sub>down</sub> | Downstroke velocity (minimum derivative) | PCA-denoised decay curve (Pass 2) |

For every biomarker, the pre-to-post change was summarised as an absolute change ΔX = X_post_ − X_pre_ and a relative change Δ_rel_X. Amplitude-type biomarkers (*B*, *P*_abs_ and the calcium velocities) were normalised to the pre-pacing amplitude *P*_rel,pre_, while the remaining biomarkers used the ordinary fractional change (exact definitions in Appendix S1.2). These Δ_rel_ values are the quantities compared statistically below. For simplicity, in the remainder of the manuscript we refer to each biomarker only by its symbol and omit the prefix Δ_rel_. Unless stated otherwise, in both the *in vitro* and *in silico* sections, every mention of a biomarker therefore denotes its relative pre-to-post change as defined in Appendix S1.2.

#### Visual classification of high-voltage responses

The responses observed during the HV phase were categorised into six types (Table 2), following the classification of Jan et al. [28]. Types A to D were *non-electroporated* and types E and F *electroporated*, type E was recoverable (could be paced 1 min after HV) whereas type F was non-recoverable (could not be paced 1 min after HV). This scheme defined the positive (E, F) and negative (A to D) classes for the analyzes below, with Control cells as an additional negative reference.

**Table 2.** Visual classification of high-voltage responses.

| **Type** | **Description** |
|---|---|
| A | No discernible response in any signal |
| B | Ca<sup>2+</sup> response, no action potential |
| C | Occasional action potential (not every pulse) |
| D | Regular contractions (every pulse) |
| E | Atypical signals during HV application |
| F | Atypical signals during HV application, no response to post-pacing or irregular contractions / Ca<sup>2+</sup> oscillations |

##### High-voltage phase analysis

The HV phase was analyzed for two optical signatures of electroporation, computed independently for the FluoVolt and Rhod-2 signals. The first signature was a baseline transition, which always means an increase in the signal baseline. The second signature was a frequency transition, which always means an increase in beat rate. For each signal, we checked whether each of these two transitions occured, we also recorded the time at which it happened. We quantified baseline increase magnitude as Δ*B_V,_*_HV_ for voltage and Δ*B_Ca,_*_HV_ for calcium, and baseline transition time as *t_B,V_* for voltage and *t_B,Ca_* for calcium. We also quantified peak count as *n*_peaks*,V*_ for voltage and *n*_peaks*,Ca*_ for calcium, and frequency transition time as *t_f,V_* for voltage and *t_f,Ca_* for calcium. Here, *V* denotes the voltage signal (FluoVolt), *Ca* denotes the calcium signal (Rhod-2), *B* denotes baseline, *f* denotes frequency, peaks denotes peak count, and HV denotes the HV phase. A cell was considered to show an electroporation transition if either signature was detected on either signal. The detection procedure and its parameters (Table 4) are given in Appendix S1.3.

#### Statistical analysis

Cells were grouped as *Control* (cells that received no HV stimulation but were prepaced and postpaced identically to the other cells), *Non-Electroporation* (visual classes A to D pooled) and *Electroporation* (class E), class F was excluded from the pre-to-post comparison. Coverslip identity was modeled as a random effect and the significance threshold was *α* = 0.05 throughout.

Before the group comparison, per-biomarker diagnostics assessed coverslip-to-coverslip variability (Kruskal–Wallis test), normality of the Δ_rel_ values (Shapiro–Wilk test) and, within the pooled *Non-Electroporation* group, confounding between coverslip and class label (*χ*^2^ test of independence).

The primary comparison used an aligned rank transform [30] followed by a linear mixed model with a coverslip random intercept. The omnibus group effect was tested by a likelihood ratio test and confirmed by a Freedman–Lane permutation procedure [31] (10000 permutations), chosen because it makes no assumption that a coverslip belongs to a single group. The three pairwise contrasts (*Control* vs. *Non-Electroporation*, *Control* vs. *Electroporation*, *Non-Electroporation* vs. *Electroporation*) were each refit on their own pair of groups, with effect sizes reported as the rank-biserial correlation [32, 33]. All *p*-values were adjusted with the Benjamini–Hochberg false discovery rate (FDR) procedure, applied separately to the omnibus and pairwise families, pairwise contrasts are reported only for biomarkers whose omnibus effect survived correction. The full model specification is given in Appendix S1.4.

Associations with dose were quantified by Spearman’s rank correlation. For electroporated cells (classes E and F pooled), *V*_norm_ was correlated with eight HV transition metrics (baseline shift magnitude, baseline transition time, post-transition peak count, and frequency transition time, each for FluoVolt and Rhod-2), with *p*-values FDR-corrected across the eight metrics, peak-count correlations were restricted to cells with a detected frequency transition. Separately, the relationship between *V*_norm_ and class label across all classes (*Control* and A to F) was assessed by Spearman’s correlation against an ordinal severity scale (*Control* = 0, A to F = 1 to 6).

### In silico single-cell model

#### Modeling framework

The *in silico* single-cell model extends the Courtemanche human atrial AP model [34] with three mechanisms added to represent electroporation. First, the calsequestrin (CSQN)-threshold calcium-release mechanism adapted from the Luo–Rudy dynamic model [35, 36] captures sarcoplasmic reticulum (SR) calcium overload-induced release, which is required to reproduce the post-electroporation calcium oscillations observed experimentally [19, 28]. Second, dynamic calcium binding to the Rhod-2 indicator is added so the model can be calibrated against the measured fluorescence (calcium-bound dye) rather than free cytosolic calcium. Third, and most importantly, the electroporation leak current is implemented with the full Goldman–Hodgkin–Katz (GHK) electrodiffusion formalism, representing ion leakage through field-formed membrane pores and its effect on membrane potential and intracellular ion concentrations. The latter two modifications follow previous work [28, 37]. The full formulation of the pore currents, the CSQN-threshold release, the Rhod-2 binding and the ion-concentration equations, together with every state variable and parameter, is given in Appendix S2.1. The model is implemented in openCARP [38]. All terms added to the original model are shown with underlines:

The membrane potential evolves as

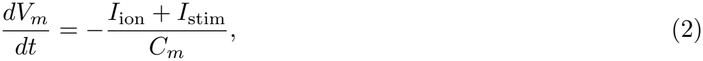

where *C_m_* is the membrane capacitance, *I*_stim_ the stimulus current, and *I*_ion_ the sum of all ionic currents, with the electroporation current *I_ep_* added to the Courtemanche formulation:

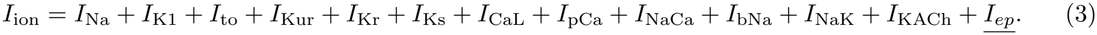

The electroporation leak current is the sum of the GHK pore currents of the four permeant species:

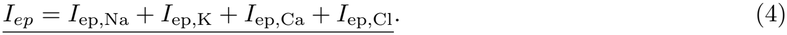

Each type current scales with the number of open pores *N* (*t*),

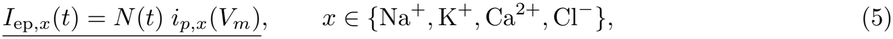

where *i_p,x_* is the GHK electrodiffusion current of ion *x* through a single pore, which depends on the membrane potential and on the intracellular and extracellular concentrations. The ions carried by the pores also change the intracellular concentrations of Na^+^, K^+^ and Ca^2+^, which are dynamic state variables of the model (Appendix S2.1). Each pulse of the high-voltage protocol creates *N*_pores_ pores instantaneously, which then reseal exponentially with time constant *τ*_res_; pores created by successive pulses accumulate:

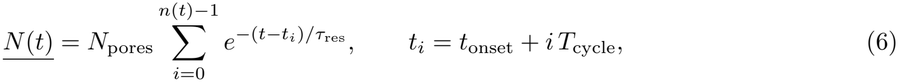

for *t* ≥ *t*_onset_ and *N* (*t*) = 0 before. Here *t* is measured from the start of the protocol, *T*_cycle_ is the interval between pulses, *n*_pulses_ the total number of pulses in the protocol (1 to 8 in this study), and *n*(*t*) = min(⌊(*t* − *t*_onset_)*/T*_cycle_⌋ + 1*, n*_pulses_) the number of pulses delivered by time *t*. No pores are created after the last pulse, and *N* (*t*) then decays with *τ*_res_. The number of pores per pulse *N*_pores_ and the characteristic pore resealing time *τ*_res_ are the two electroporation parameters that are varied across cells and infered from the experimental recordings in the following sections.

The full formulation of the pore currents, the CSQN-threshold release, the Rhod-2 binding and the ion-concentration equations, together with every state variable and parameter, is given in Appendix S2.1.

#### In silico Experiment protocol

The ionic model described above was used to reproduce the *in vitro* experiments. Chronic AF remodeling was applied following Loewe *et al.* [39], scaling seven ionic parameters relative to their sinus rhythm baseline: *I*_CaL_ (×0.45), *I*_to_ (×0.35), *I*_Kur_ (×0.50), *I*_Ks_ (×2.0), *I*_K1_ (×2.0), *I*_NaCa_ (×1.6), and the maximal SR Ca^2+^ leak from the network SR (*I*_up_, */*1.5). All other parameters were kept at the Courtemanche baseline of the openCARP implementation [38].

Each simulation reproduced the five-phase *in vitro* protocol (pre-pacing, a pre-HV wait, the HV phase, a post-HV wait, and post-pacing), using a time step of 0.01 ms during stimulated phases and 0.1 ms during unstimulated ones. In pre-pacing, the cell was paced for 60 cycles (60 s) at a basic cycle length (BCL) of 1000 ms with 2 ms, 15 µA/µF stimuli to reach the AF-remodeled limit cycle. The human model used a 1000 ms BCL, a relatively slow human heart rate, analogous to the 500 ms BCL used for rats, so that both models would show similar relative action potential duration (APD) changes. Biomarkers were extracted from the last 10 cycles (matching the *in vitro* window) by the methods explained in Section Signal processing and biomarker extraction and Appendix S1.2, omitting the ensemble averaging and PCA denoising, which are unnecessary for noise-free simulated signals. A 10 s wait then reproduced the approximate time needed to switch from the pacer to the HV device *in vitro*. In the HV phase, eight pulses were delivered at a BCL of 1000 ms, consistent with the *in vitro* protocols [28]. Membrane pores were introduced as explicit model parameters and varied across experiments, influence of electric fields on pore opening was neglected. Furthermore, the pulses themselves were delivered as standard intracellular stimulation, representing the *in vitro* HV pulses. A 1 min unstimulated wait then allowed pore resealing, as *in vitro*. Finally, post-pacing applied 10 cycles with the pre-pacing settings and the same biomarker calculation. All figures and biomarkers use dye-bound calcium rather than free intracellular calcium, to maximise comparability with the experiments. A cell was classified as non-excitable when fewer than five beats crossed the −40 mV excitability threshold on the upstroke.

#### Sensitivity Analysis

A global sensitivity analysis was performed to quantify how each model parameter influences the pre-to-post biomarker changes and the HV phase biomarkers induced by the electroporation protocol and to identify pairwise parameter interactions. Twelve parameters were included: the two electroporation protocol parameters (*N*_pores_ and *τ*_res_) and ten sarcolemmal ion currents (*I*_Na_, *I*_K1_, *I*_to_, *I*_Kr_, *I*_Ks_, *I*_CaL_, *I*_NaK_, *I*_NaCa_, *I*_pCa_, *I*_Kur_). Only transmembrane currents directly exposed on the sarcolemma were varied and the background leak currents and the sarcoplasmic reticulum fluxes (sarco/endoplasmic reticulum Ca^2+^-ATPase (SERCA), RyR2) were excluded and held fixed at their AF-remodeled values. Each of the ten currents was varied by a multiplicative factor between 0 and 1 applied to its AF-remodeled value (1.0 corresponds to the AF-remodeled value and 0.0 to complete functional loss), applied to the post-HV waiting period and the post-pacing phase. The pre-pacing and HV phases always used the fixed AF-remodeled baseline, because the goal was to analyze the sensitivity of the electroporation response. *N*_pores_ was varied over [0.5, 3000] on a logarithmic scale and *τ*_res_ over [1000, 120000] ms on a linear scale. The number of pores was treated as a continuous quantity rather than rounded to an integer. Two complementary methods were used to characterize the influence of the parameters. The one-at-a-time (OAT) analysis is computationally cheap and reveals the shape of the individual response to each parameter. The variance-based Sobol analysis covers the full joint parameter space and captures pairwise interactions that the OAT analysis cannot detect.

##### One-at-a-time analysis

Three separate OAT sweeps were performed, each holding every parameter not currently being varied at an explicit background value, to test whether parameter rankings were stable across electroporation dose and current state. Two sweeps varied all ten sarcolemmal currents, each swept across 9 levels in [0, 1], against two fixed electroporation backgrounds: *N*_pores_ ∈ {0, 2}, with *τ*_res_ held at 120000 ms in both, whichever current was not currently being varied remained at its AF-remodeled baseline (factor 1.0), and the pre-to-post biomarkers were taken as outputs. One further sweep varied *N*_pores_ and *τ*_res_ jointly, each swept across 9 levels, against a shared background of *N*_pores_ = 2 and *τ*_res_ = 120000 ms: when *τ*_res_ was the swept parameter, *N*_pores_ was held at 2, and when *N*_pores_ was the swept parameter, *τ*_res_ was held at 120000 ms. Every current was held at its AF-remodeled baseline (factor 1.0) throughout this sweep, and both the pre-to-post and the HV-phase biomarkers were taken as outputs, since these two protocol parameters act during the HV phase. The sweep over *N*_pores_ and *τ*_res_ was then repeated with the CSQN overload threshold raised to *csqn*_th_ = 100000 mM, a value that cannot be reached and therefore disables the overload-triggered calcium release, isolating the contribution of that mechanism to the response.

The influence of parameter *θ_i_* on biomarker *q* was quantified as the ratio of that parameter’s own interquartile range across its swept values to the interquartile range of the full biomarker column, IQR(*q* | *θ_i_*)*/*IQR(*q*). Simulations in which the post-pacing phase failed to reach the excitability threshold (fewer than 5 beats crossing −40 mV) were flagged as non-excitable and were excluded from the influence calculation. This influence measure is unsigned by construction, since an interquartile range cannot be negative. Direction was recovered by computing the Spearman rank correlation between each parameter and biomarker pair: the influence score was multiplied by −1 if the correlation was negative, and left positive otherwise.

##### Sobol variance decomposition

Sobol variance decomposition [40, 41] was used to partition the variance of each biomarker output among individual parameters and their pairwise interactions, across the full 12-parameter set. For each biomarker *q*, the total-order index *S_T,i_* measures the fraction of variance attributable to parameter *θ_i_* including all higher-order interactions, the first-order index *S*_1*,i*_ measures the fraction attributable to *θ_i_* alone, and the second-order index *S*_2*,ij*_ measures the additional variance arising from the pairwise interaction between *θ_i_* and *θ_j_* beyond their individual effects. Unlike the OAT design, every parameter varies jointly and continuously within its declared range in every sample, with no fixed background for any parameter.

Sobol sequences were generated using the Saltelli scheme [42] with a base sample size of *N* = 256, yielding *N* (2*D* + 2) = 256 26 = 6656 model evaluations in total, where *D* = 12 is the number of parameters. Only the 8 biomarkers found to be statistically significant in the *in vitro* group comparison (Table 7, FDR-corrected *p <* 0.05) and in the HV transition analysis (Table 3) were used as outputs: Δ*T*_peak*,V*_, Δ*P*_rel*,V*_, ΔAPD_90_, Δ*B_Ca_*, Δ*P*_rel*,Ca*_, Δ*B_V,_*_HV_, Δ*B_Ca,_*_HV_, and *t_B,Ca_*. The three HV transition biomarkers were assessed only against the two protocol parameters (*N*_pores_, *τ*_res_) and excluded from the ion current analysis, since the current damage overrides are applied only after the HV phase (during the post-HV wait and the post-pacing phase) and therefore cannot influence the HV biomarkers. Non-excitable design points were excluded prior to variance estimation. Indices were estimated using the SALib library [43] with second-order computation enabled. The mean total-order index *S̅_T,i_* = *D^−^*^1^Σ*_q_ S_T,i,q_* was used to produce an overall parameter ranking across all biomarkers, and the second-order interaction matrix (entries ⟨|*S*_2*,ij*_|⟩*_q_* averaged over biomarkers) was visualised as a symmetric heatmap to identify the dominant pairwise couplings.

**Table 3.** *V*_norm_ vs. HV transition metrics, *Electroporated* group (E+F pooled across electroporation duration). Row shading: green and *^∗^* = significant (*p*_FDR_ *<* 0.05), red = not significant, grey = undetermined (insufficient data). *ρ* = Spearman correlation.

| **Parameter** | **n** | *ρ* | **p**-value | **p**<sub>FDR</sub> |
|---|---|---|---|---|
| Δ*B*<sub>*V*,HV</sub> | 189 | 0.242 | < 0.001 | 0.002* |
| *t*<sub>*B*,*V*</sub> | 189 | -0.080 | 0.275 | 0.440 |
| *n*<sub>peaks,*V*</sub> | 13 | 0.145 | 0.636 | 0.727 |
| *t*<sub>*f*,*V*</sub> | 13 | -0.244 | 0.422 | 0.562 |
| Δ*B*<sub>*Ca*,HV</sub> | 308 | 0.191 | < 0.001 | 0.002* |
| *t*<sub>*B*,*Ca*</sub> | 308 | -0.248 | < 0.001 | < 0.001* |
| *n*<sub>peaks,*Ca*</sub> | 100 | 0.132 | 0.191 | 0.381 |
| *t*<sub>*f*,*Ca*</sub> | 100 | -0.018 | 0.856 | 0.856 |

#### Simulation-based inference and phenotyping

We used simulation-based inference (SBI) to infer a full posterior distribution over parameters (a population of models) rather than a single parameter set fitted to the mean response because the model is easy to simulate but has an intractable likelihood [44]. Training data for SBI was generated by running the full prepace, HV, waiting, postpace pipeline across an eight-dimensional parameter space [44]. The two electroporation parameters were the number of pores *N*_pores_ and the characteristic pore resealing time *τ*_res_. The six remaining parameters were the membrane currents identified as influential in the sensitivity analysis of the previous section: *I*_Na_, *I*_K1_, *I*_CaL_, *I*_NaCa_, *I*_pCa_, and *I*_NaK_. All other model parameters were fixed at their AF-remodeled baseline values.

Sampling proceeded in two steps. First, 1000 unique combinations of the two electroporation parameters were drawn by Latin hypercube sampling, which divides each parameter range into equal strata and draws one sample per stratum. For each draw, a coordinate *u* ∼ 𝒰(0, 1) determined *N*_pores_ through a three-segment log-uniform mixture,

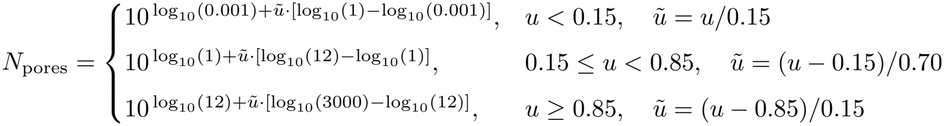

where ũ rescales each sub-interval of *u* back onto 𝒰(0, 1). The low-dose segment (15 % of the combinations) was thus drawn log-uniformly over [0.001, 1], the bulk segment (70 %) log-uniformly over [1, 12], and the high-dose tail (15 %) log-uniformly over (12, 3000]. *τ*_res_ was sampled uniformly between 1000 and 120000 ms, independently of *N*_pores_. Second, these 1000 combinations were replicated to reach a total of 75000 parameter sets, and each replicate was paired with an independent Latin hypercube draw of the six membrane currents, sampled as factors in [0, 1] relative to baseline. This scheme means the electroporation parameters take only 1000 distinct values across the database, whereas the membrane currents vary continuously across all 75000 samples. Because the expensive HV phase depends only on the electroporation parameters, it was computed once per electroporation combination and reused across its current replicates. For each simulation, the relative changes of all AP, calcium transient, and HV biomarkers were computed and stored alongside the corresponding parameters.

Calibration to the *in vitro* data was performed by SBI in its approximate Bayesian computation (ABC) form [44, 45]: the eight biomarkers found significant in the *in vitro* pre/post and HV comparisons (FDR *<* 0.05) were used as summary statistics, standardised against the simulated population, and compared between each measured cell and every database simulation using a Euclidean distance, with the HV features weighted three times more than the pre/post features. Before matching, coverage of the observed biomarker ranges by the database was verified. For each cell, the 5 closest simulations were retained as the posterior population of parameter sets consistent with that cell’s phenotype. This inferred population was then restricted to the *electroporated* cells and projected onto the first three principal components of the standardised biomarkers of the matched simulations. Because simulating all cell phenotypes at the tissue level was computationally infeasible, we selected four representative phenotypes to capture tissue-level population variability while keeping simulations tractable. The space was partitioned into *K* = 4 phenotypes by *k*-means clustering, and for each cluster a medoid was selected as the match point closest to the cluster centroid. Then, the rank-1 (single closest) matched simulation of each medoid cell provided that phenotype’s representative parameter set (the six current factors, the reference pore number *N*_ref_ and the characteristic pore resealing time), which were carried forward as the four phenotypes used in the tissue simulations. The monotonic dependence of each current on pore number was additionally assessed by Spearman rank correlation as a diagnostic of the electroporation dose response.

### In silico tissue model

#### Tissue model and reentry induction

Two-dimensional monodomain simulations were performed in openCARP [38] on a 120 × 120 mm triangulated slab (spatial resolution 0.375 mm) using the same electroporation-extended Courtemanche ionic model as the single-cell study. The whole slab was assigned the chronic AF-remodeled substrate defined in Section In silico Experiment protocol [39], so that the tissue baseline is identical to the single-cell configuration. An anisotropic fiber field was used with longitudinal conduction velocity of 0.4 m s*^−^*^1^ in the direction of the x axis. The ratio between longitudinal and transversal conduction velocity was set to 1.91, and the monodomain conductivity was tuned independently in both the longitudinal and transversal directions using the parameterization method of Costa et al. [46, 47]. The monodomain PDE was integrated at Δ*t* = 20 *µ*s. The single-cell model was first paced to a limit cycle (60 beats) and its state transferred into the tissue. A sustained functional rotor was induced with a cross-field S1–S2 protocol: four planar S1 beats from the left edge (BCL 550 ms) followed by a single S2 square stimulus delivered across the lower-left quadrant of the slab. The S2 coupling interval was swept and the interval of 230 ms, which produced a rotor that remained active for at least 7 s was retained. The corresponding state was saved 1 s after the S2 and used as the common initial condition for all subsequent runs.

#### Phenotype-specific electroporation

The four tissue phenotypes were the four single-cell electroporation phenotypes derived by SBI as described in Section Simulation-based inference and phenotyping (the rank-1 matched simulation of each cluster medoid), each defined by its six inferred sarcolemmal current factors (*I*_Na_, *I*_K1_, *I*_CaL_, *I*_NaCa_, *I*_pCa_, *I*_NaK_), a reference pore number *N*_ref_ and a characteristic pore resealing time *τ*_res_. Each factor associated to each damaged ion channel was inferred from the single-cell simulations as the fraction of ion current remaining at that phenotypes’ pore dose. This inferred value is one known point on the damage curve. The damage curve is the mapping between pore dose and the reduction factor of each ion channel, and this one known point is used to set that mapping. The factor was therefore not held at a the single constant inferred value: for a pore number *N*, each current was scaled by

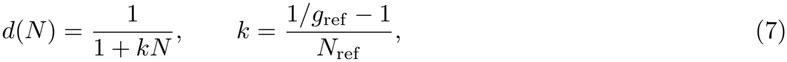

with *d*(0) = 1 (no damage), *d*(*N*_ref_) = *g*_ref_ (the inferred factor), and *d*(*N*) → 0 as *N* → ∞. The factor applied to each current in the model was the product of its AF-remodeling factor (Section In silico Experiment protocol) and this damage factor, so the phenotype sets only the rate at which the hyperbolic damage function decays with pore number while the untreated substrate remains at the shared AF baseline. As in the single-cell model, the SR overload threshold *csqn*_th_ was held fixed for all phenotypes so that the untreated (*N* = 0) case is a common control, and non-inferred currents kept their AF-remodeled values. Restarting from the saved rotor, pores were opened uniformly across the slab 1 ms after restart. Consistent with the single-cell protocol, the cumulative load of the eight HV pulses was applied as a single equivalent pulse carrying eight times the swept pore number (*N*_pores_ = 8*N*). Each configuration was observed in 1 s stages for up to 5000 ms, and stopped early once no node had activated during the last 150 ms of a stage. Every (phenotype, pore number) combination was simulated at *N* ∈ {0, 0.25, 0.5, 0.75, 1, 1.5, 2.25, 2.75, 6}.

#### Conduction-velocity reduction

To model the additional gap junction uncoupling caused by electroporation, a second set of runs reduced intercellular coupling as a hyperbolic function of pore number, *c*(*N*) = 1*/*(1 + *k^′^N*) with *c*(1) = 0.69 (the reported 20 kV cm*^−^*^1^, 5-min gap junction intracellular coupling value [24]), scaling the monodomain conductivity so that conduction velocity fell as 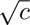. By construction *c*(0) = 1, so the untreated case is unchanged and the slowing increases monotonically with dose.

#### Outcome classification and analysis

Each run was classified based on their activation patterns, using the same −40 mV excitability criterion as the single-cell model (Section In silico Experiment protocol): an activation was an upward crossing of −40 mV with d*V/*d*t >* 5 mV ms*^−^*^1^ and a 50 ms refractory blanking. A run was scored as a *sustained rotor* if activation anywhere in the tissue continued to within 150 ms of the end of the observation window. It was scored as *terminated* if reentry occured but ceased earlier and the tissue repolarized. Reentry means at least two activations at some node. It was scored as *single-pass* if no node activated more than once after the pulse. It was scored as *quenched* if the tissue repolarized and no activation followed the pulse. It was scored as *depolarized block* if more than half of the sampled nodes remained above - 40 mV during the last 150 ms without upstrokes. Rotor survival was taken as the time of the last activation after the pulse. Dominant frequency (DF) quantified the activation rate of reentry. For each node, it was defined as the frequency of maximum power in the transmembrane voltage spectrum, computed by Fast Fourier Transform from 100 ms after the electroporation pulse to 100 ms after the node’s last activation. The peak was searched within a 1–20 Hz band, excluding low-frequency baseline drift and depolarized plateaus as well as upstroke harmonics. Only nodes with at least four activations were included, and the tissue-level DF was the median across these nodes. For rotors that terminated after too few cycles, DF was instead estimated as the inverse of the median activation interval, computed per node (at least two activations) and taken as the median across nodes. Because this time-domain estimate is not directly equivalent to the spectral DF, it is marked with a tilde in the figures.

Outcomes and dominant frequencies were summarised as phenotype×pore-number outcome maps. The full analysis was run independently for the control and reduced-conduction-velocity conditions. In the control condition, CV remained constant for all pore numbers and was unaffected by the pore dose, whereas in the reduced-conduction-velocity condition CV slowed progressively with increasing pore number. In both scenarios, the ion channel damage caused by electroporation was modeled using the same per-phenotype damage curve, given by Equation (7). The two outcome maps were then compared to isolate the effect of electroporation-mediated conduction slowing.

### Use of AI tools

Claude (Anthropic; models Claude Opus 5.5 and Claude Sonnet 5.5), accessed through the Claude chat interface, was used between February and November 2026 to help write, refactor and debug pipeline code, and to edit the wording of the manuscript and the supplementary text. The study design, the model, the interpretation of the results and all conclusions are the authors’ own. The authors reviewed the generated code and text, ran the pipelines themselves, and checked the outputs against earlier results and against the in-vitro data. No AI tool was used to create or alter primary data.

## Results

### In vitro cardiomyocyte experiments

The experimental data comprised a hierarchical structure of 28 animals, 215 coverslips, and 689 cells in total. The 200 ns group comprised 255 cells from 10 animals, the 2 µs group comprised 209 cells from 10 animals, the 100 µs group comprised 180 cells from 11 animals, and the *Control* group comprised 45 cells from 17 animals. The distribution of visual classifications across all cells was as follows: Class F (*n* = 335), Class E (*n* = 105), Class B (*n* = 71), Class D (*n* = 64), Class A (*n* = 46), *Control* (*n* = 45), and Class C (*n* = 23). *Non-electroporated* cells (types A–D) comprised 204 cells, while *Electroporated* cells with confirmed HV transitions (types E–F) comprised 440 cells. Of these, the Δ_rel_ group comparison below used 43 *Control*, 203 *Non-Electroporation*, and 105 *Electroporation* cells with a valid measurement for the biomarker in question (a small number of cells per group lacked a usable pre- or post-pacing value for some biomarkers and were excluded from that specific comparison).

Representative pre-pacing and post-pacing signals for a Class E cell are shown in Fig. 12 in Appendix S1.5. The ensemble-averaged signals carried considerably less noise compared to the raw signals, though certain oscillations remained. The PCA-based reconstruction, fit many of the complex signal components without being distorted by the oscillatory noise. These reconstructed signals formed the basis for all subsequent biomarker analyzes.

Analysis of Δ_rel_ biomarkers (Fig. 2) revealed that electroporation drove the predominant changes across both voltage and calcium parameters, with the *Non-Electroporation* group closely resembling *Control* cells. Because the biomarker distributions departed from normality and some coverslip-level batch effects were present in the *Non-Electroporation* group, all comparisons used rank-transformed outcomes in a linear mixed effects model with a random intercept for coverslip. The normality and batch effect diagnostics are reported in Tables 5 and 6 of Appendix S1.5.

**Fig 2.**
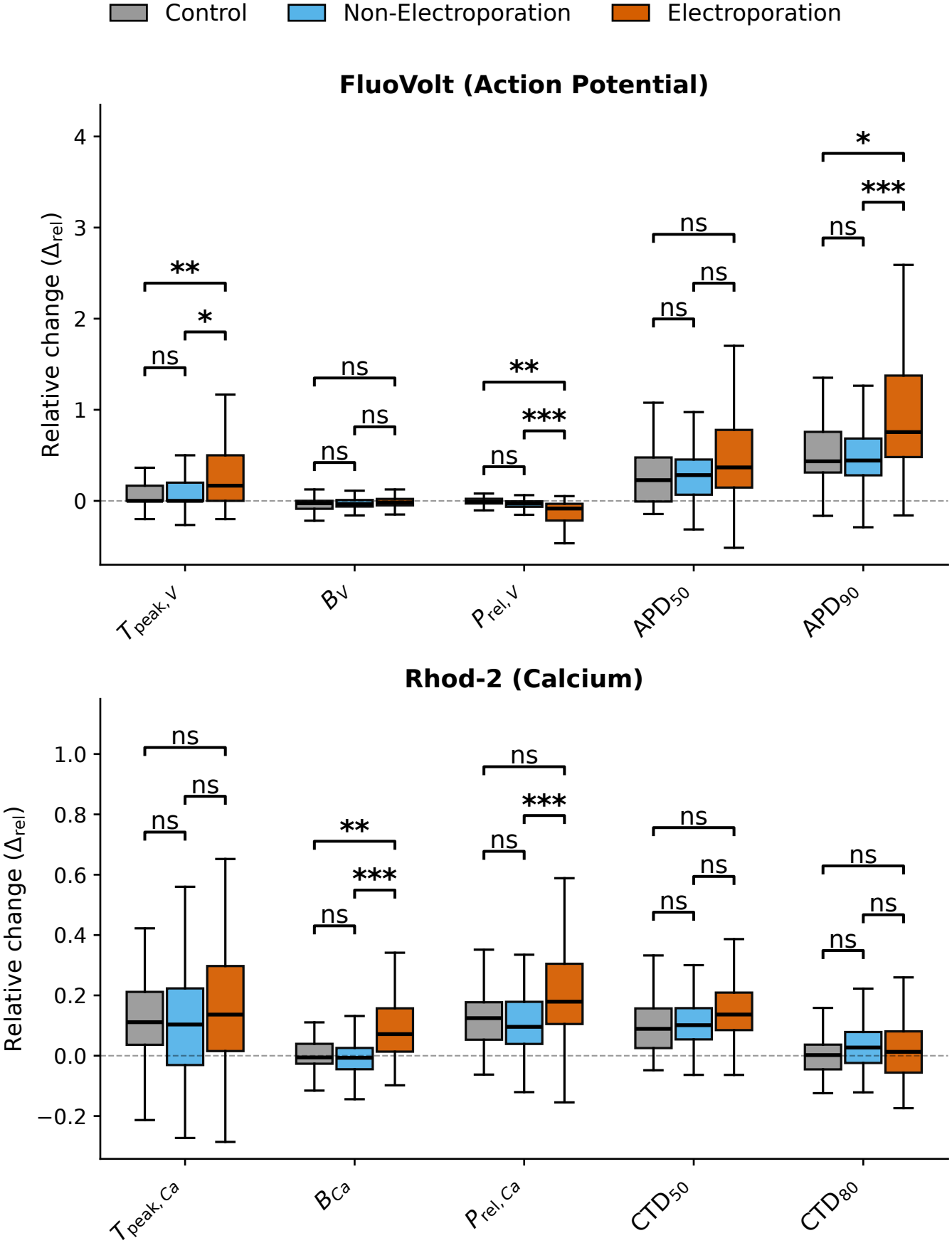
Relative changes in voltage and calcium biomarkers. Relative change (Δ_rel_, post-pacing vs. pre-pacing) of voltage (FluoVolt, top) and calcium (Rhod-2, bottom) biomarkers in the *Control* (*n* = 43), *Non-Electroporation* (*n* = 203) and *Electroporation* (*n* = 105) groups. Voltage: *B_V_*, baseline fluorescence; *P*_rel*,V*_, relative amplitude; *T*_peak*,V*_, time from stimulus to peak; APD_50_ and APD_90_, action potential duration at 50 % and 90 % repolarization. Calcium: *B_Ca_*, baseline fluorescence; *P*_rel*,Ca*_, relative amplitude; *T*_peak*,Ca*_, time from stimulus to peak; CTD_50_ and CTD_80_, CTduration at 50 % and 80 % recovery. Boxes show the median and interquartile range, whiskers the data range without outliers. Brackets show FDR-adjusted pairwise comparisons: *^∗^p <* 0.05, *^∗∗^p <* 0.01, *^∗∗∗^p <* 0.001, ns = not significant. See Appendix S1.2 for definitions and processing.

The rank-transformed linear mixed effects model identified five biomarkers with a significant omnibus group effect after FDR correction (Table 7, Appendix S1.5): three parameters of the FluoVolt (voltage-sensitive dye) signal (APD_90_, *P*_rel*,V*_, *T*_peak*,V*_) and two parameters of the Rhod-2 (calcium-sensitive dye) signal (*B_Ca_*, *P*_rel*,Ca*_). The FluoVolt baseline fluorescence (*B_V_*), APD_50_, and the Rhod-2 parameters *T*_peak*,Ca*_, CTD_50_, CTD_80_, upstroke velocity (*v*_up_) and downstroke velocity (*v*_down_) did not reach significance (*p*_FDR_ = 0.202, 0.088, 0.648, 0.065, 0.126, 0.432, and 0.648, respectively).

Pairwise contrasts revealed a consistent pattern across the five biomarkers with significant omnibus effects (Table 8, Appendix S1.5): *Control* and *Non-Electroporation* did not differ significantly for any biomarker, in any comparison. For four of the five biomarkers (*T*_peak*,V*_, *P*_rel*,V*_, APD_90_, *B_Ca_*) *Electroporation* differed significantly from both *Control* (*p*_FDR_ ≤ 0.019) and *Non-Electroporation*. *Electroporation* prolonged the FluoVolt APD_90_ (rank estimate up, *p*_FDR_ *<* 0.001 versus *Non-Electroporation*) and *T*_peak*,V*_ (up, *p*_FDR_ = 0.013 versus *Non-Electroporation*), while reducing the relative peak amplitude of the FluoVolt signal (*P*_rel*,V*_, down, *p*_FDR_ *<* 0.001 versus *Non-Electroporation*). *Electroporation* also elevated the Rhod-2 baseline fluorescence (*B_Ca_*, up, *p*_FDR_ *<* 0.001 versus *Non-Electroporation*).

For the relative peak amplitude of the Rhod-2 signal (*P*_rel*,Ca*_), only the *Non-Electroporation* vs *Electroporation* contrast was significant (up, *p*_FDR_ *<* 0.001). The *Control* vs *Electroporation* contrast did not reach significance (*p*_FDR_ = 0.063). Across all pairwise comparisons, every significant contrast involved *Electroporation* versus one of the other two groups (9 of 9 significant contrasts). No *Control* vs *Non-Electroporation* contrast reached significance for any biomarker.

A representative HV transition is shown in Fig. 13 in Appendix S1.5. The temporal progression showed baseline elevation preceding the onset of rapid oscillations, with the frequency transition occurring after the baseline shift.

The relationship between *V*_norm_ and HV transition metrics (Table 3, per-metric distributions shown in Appendix S1.5) showed that baseline shift magnitude increased with *V*_norm_ for both voltage (Δ*B_V,_*_HV_: Spearman *ρ* = 0.24, *p*_FDR_ = 0.002, *n* = 189) and calcium (Δ*B_Ca,_*_HV_: *ρ* = 0.19, *p*_FDR_ = 0.002, *n* = 308). Calcium baseline transition timing decreased with increasing *V*_norm_ (*t_B,Ca_*: *ρ* = - 0.25, *p*_FDR_ *<* 0.001, *n* = 308), consistent with faster transitions at higher normalized voltages. The corresponding voltage signal relationship was not significant (*t_B,V_* : *ρ* = −0.08, *p* = 0.28). Neither peak count nor frequency transition timing showed a significant relationship with *V*_norm_ for either dye. The voltage signal peak count and frequency timing metrics were assessed on a substantially smaller sample (*n* = 13) than the calcium signal equivalents (*n* = 100), limiting the power of that comparison.

The distribution of *V*_norm_ across experimental classes (Fig. 3) showed a monotonic relationship between normalized voltage and class progression (Spearman *ρ* = 0.58, *p <* 0.001, *n* = 687). Classes progressed from Class A through Classes C–D to Classes E–F with increasing *V*_norm_. Substantial overlap was observed between adjacent classes. Increasing *V*_norm_ corresponded to progression toward higher classes.

**Fig 3.**
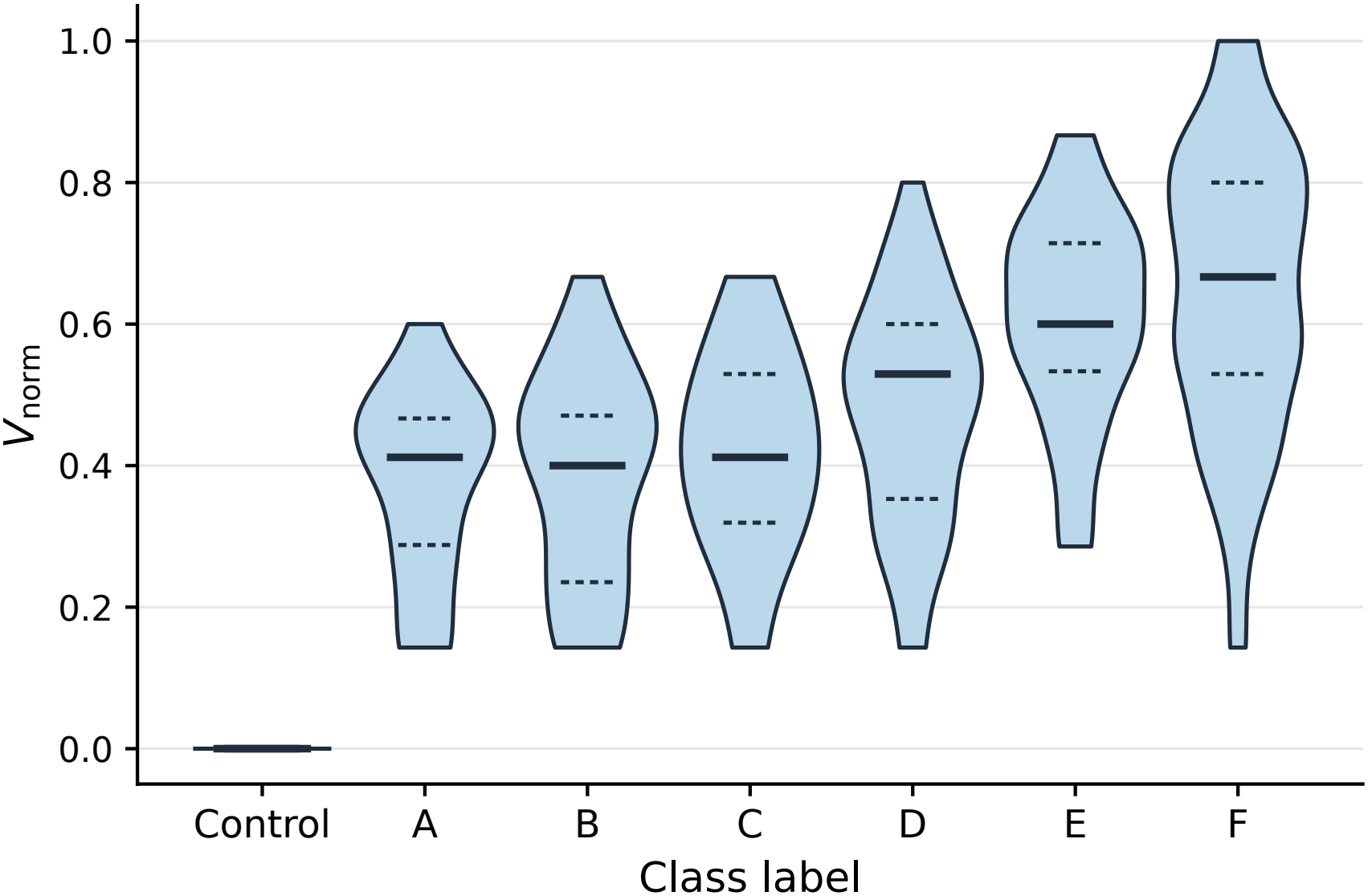
*V*_norm_ distribution across experimental classes (*Control*, A–F). Violin plot with quartiles shown. Spearman correlation coefficient and p-value between *V*_norm_ and class progression are displayed in the title.

### In silico single-cell simulations

#### Sensitivity analysis

The sensitivity of the model to the ionic conductances was first assessed with an OAT analysis, without electroporation (*N*_pores_ = 0) and with 2 pores per pulse (*N*_pores_ = 2). The resulting heatmaps and single-parameter sweeps, described in Appendix S2.2, showed similar overall pattern of parameter influence as the global sensitivity analysis.

The OAT analysis of the electroporation parameters is shown for the pre-to-post pacing biomarkers in Fig. 36 and for the HV biomarkers in Fig. 37 in Appendix S2.2. For the HV biomarkers, a small positive influence of *τ*_res_ (0.14) was observed on the baseline shift of the CT and of the AP, but not on the time at which the shift in the CT occurs. The baseline shift of both the AP and calcium is positively influenced by both *N*_pores_ and *τ*_res_, with *N*_pores_ being considerably more relevant (3.06 and 18, respectively). The time to shift in calcium is negatively influenced by *N*_pores_ (−1.25), meaning that the shift in calcium occurs earlier, while *τ*_res_ has no relevant influence in this particular setup. For the pre-to-post biomarkers, an influence of both parameters was observed on all biomarkers at a comparable level, with the following directions: for the time to peak, *τ*_res_ exerts a negative influence while *N*_pores_ exerts a positive influence. For the AP amplitude, both electroporation parameters exert a negative influence. For the APD, both parameters exert a positive influence. For the baseline of calcium, both parameters exert a positive influence. Finally, for the CT amplitude, *N*_pores_ exerts a negative influence while *τ*_res_ exerts a positive influence. A stronger influence of *τ*_res_ was found on the time to peak and the APD, and a stronger influence of *N*_pores_ was found on the amplitude of the AP, the baseline of calcium and the CT amplitude.

In Fig. 4, the results of the parameter sweep for *N*_pores_ can be observed. Notably, calcium oscillations and an earlier baseline shift were exhibited by the CT with a higher number of pores. The AP baseline also rose earlier as the number of pores increased, and beyond a certain pore number repolarization no longer occurred within the HV phase. In the post-pacing state, these calcium oscillations were still present, while a smaller amplitude and a higher baseline were shown by the AP. When the CSQN overload threshold was raised to disable the overload-triggered calcium release, the calcium oscillations disappeared (Fig. 38 in Appendix S2.2).

**Fig 4.**
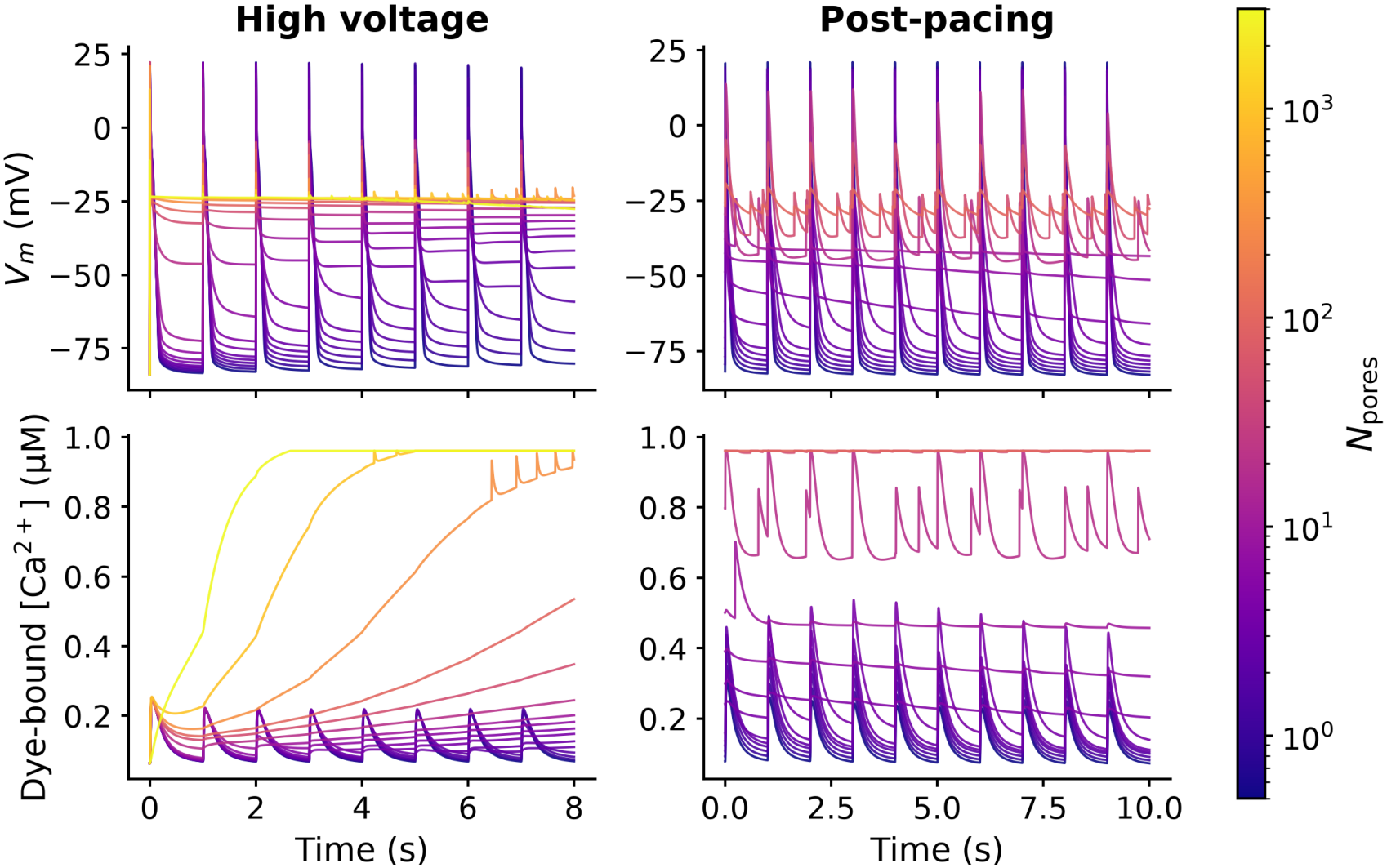
Post-pacing and high-voltage phase for a single parameter sweep of *N*_pores_ applied per pulse during the high-voltage phase (*τ*_res_ = 120 s).

In Fig. 5, the results of the parameter sweep for *τ*_res_ are shown. For this parameter, two types of behaviour were observed among the analyzed biomarkers. In the first type, barely any change was observed. In the second type, a clear change was observed, in which a shift in the baseline was found to start as soon as the second AP and to remain almost saturated thereafter, while a depolarization in the baseline of the AP was observed around the seventh AP. For the CT, normal transients were initially observed, followed by an increase in the baseline of calcium together with a decrease in its amplitude. In the post-pacing state, a more gradual change was observed for both the AP and the CT, with an increase in the baselines and a reduction in the amplitude for the AP, but an increase in the amplitude for the CT.

**Fig 5.**
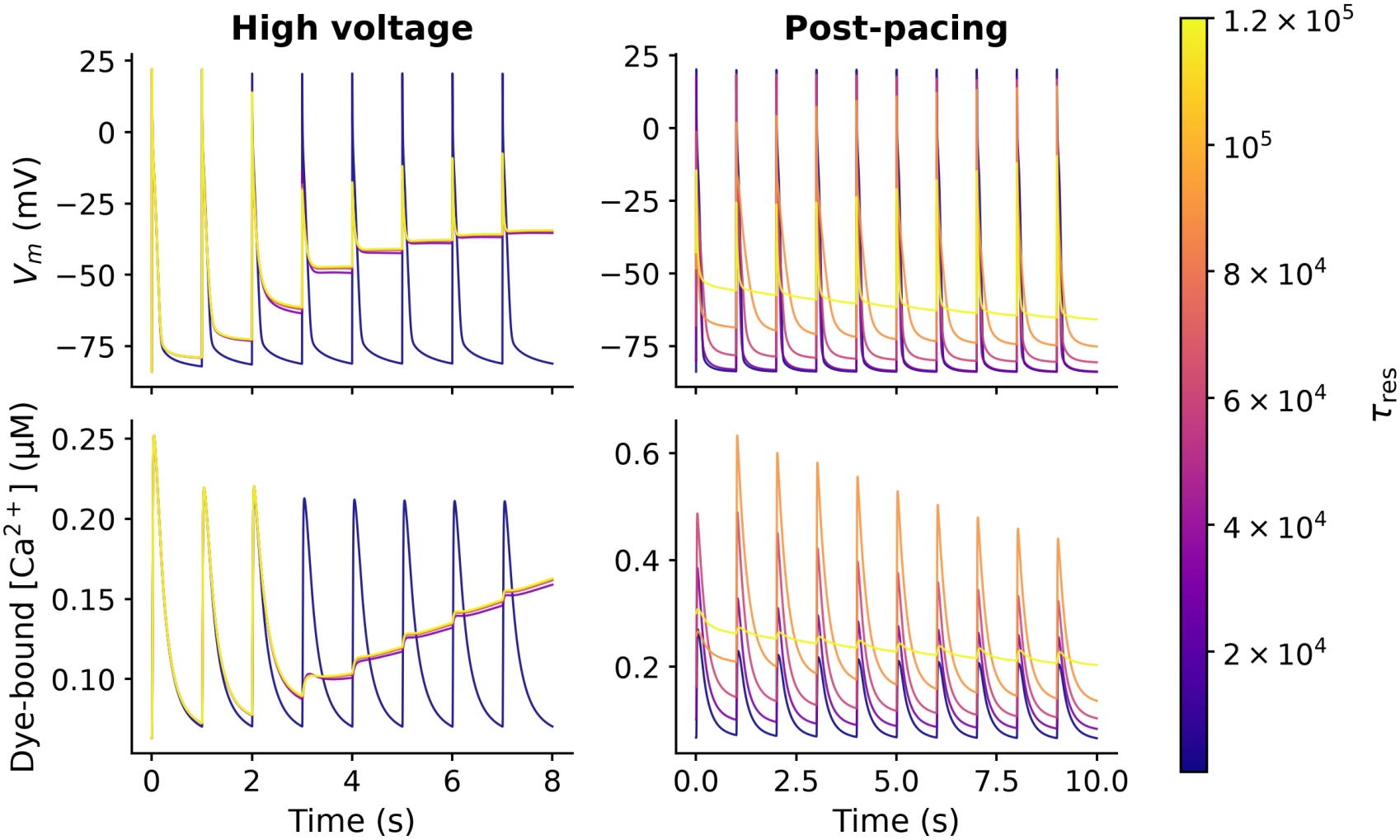
Post-pacing and high-voltage phase for a single parameter sweep of *τ*_res_ in ms with *N*_pores_ = 2 applied per pulse during the high-voltage phase.

The Sobol global sensitivity analysis, in which all parameters were varied simultaneously across their ranges, showed that the response of nearly every biomarker is dominated by two parameters: the number of pores (*N*_pores_) and the characteristic pore resealing time (*τ*_res_). For almost all outputs, the highest total-order index *S_T_* was obtained for *N*_pores_, and the leading first-order contribution was also provided by this parameter for most of them, including the HV-related shifts where its influence was particularly pronounced (Fig. 6). The second most influential parameter overall was *τ*_res_, with *S_T_* between 0.29 and 0.54 for the pre-to-post biomarkers; for the HV biomarkers, where the conductances have no influence, it was the only parameter besides *N*_pores_ for which a non-zero *S_T_* was obtained, although with modest values (0.02–0.21) (Fig. 40 in Appendix S2.2). Among the ion channel conductances, a more biomarker-specific picture was revealed. The most important conductance for AP peak was *I*_K1_ and for AP decay *I*_NaCa_, the Ca peak response was dominated by *I*_CaL_ and *I*_NaCa_, the AP time-to-peak was mainly affected by *I*_NaCa_ and *I*_NaK_, and a noticeable contribution to AP decay was also made by *I*_K1_ and *I*_NaK_ (Fig. 6). In contrast, low total-order indices were generally obtained for *I*_to_, *I*_Kr_, *I*_Ks_, and *f_G_*_Kur_ across most biomarkers, with the exception of the time to peak (*I*_Ks_: 0.33; *f_G_*_Kur_ : 0.48), which indicates that their individual and interactive effects are otherwise comparatively small (Fig. 6).

**Fig 6.**
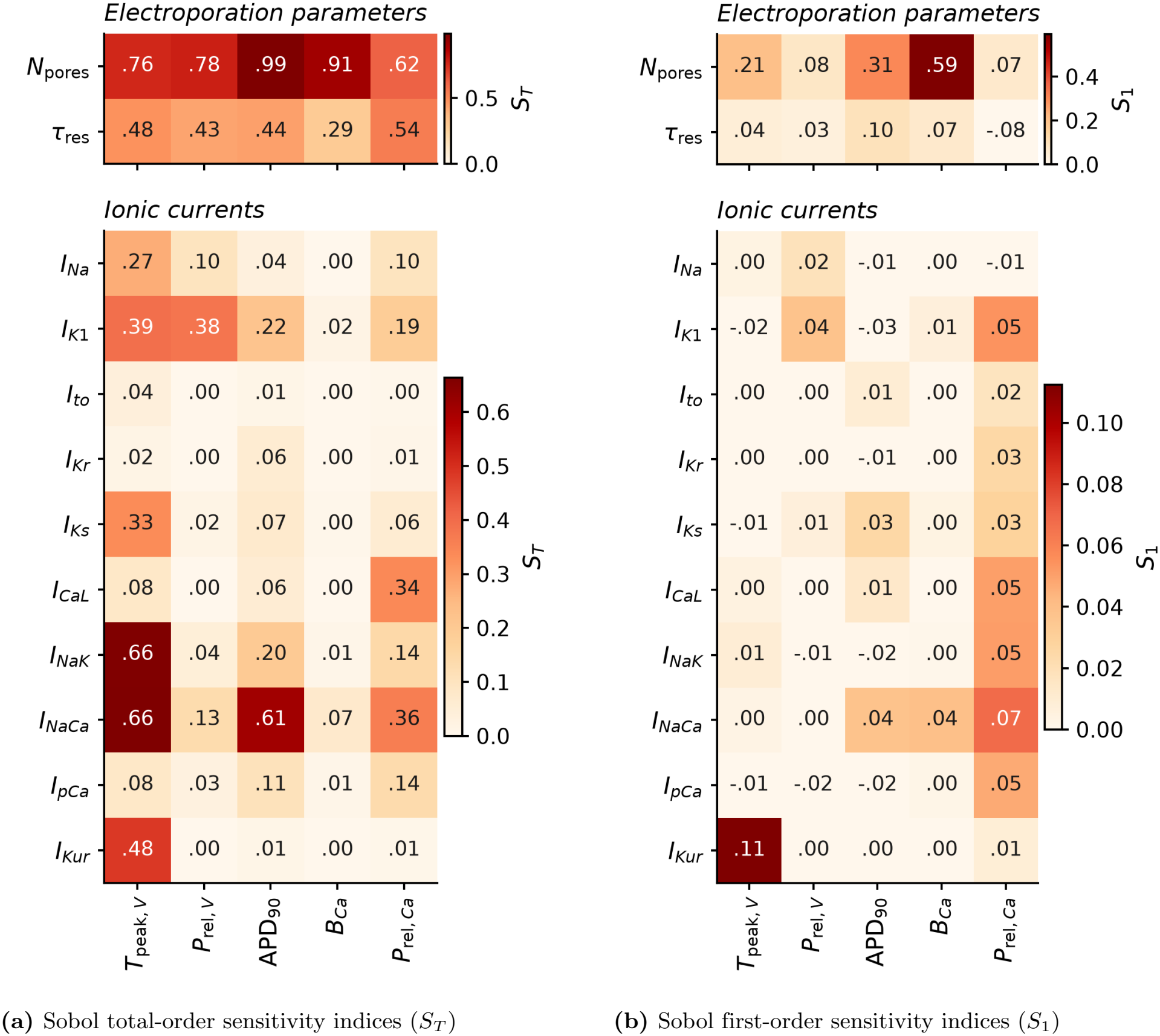
Sobol sensitivity indices of the parameters on the biomarkers comparing pre-pacing and post-pacing states. Left: total-order indices (*S_T_*). Right: first-order indices (*S*_1_).

A key feature of the first-order Sobol indices *S*_1_ is that very small or even negative values were obtained for several parameters, which indicates that most of their influence is expressed through interactions rather than through direct, independent effects (Fig. 6). This pattern was especially clearly observed for *I*_K1_, for which *S*_1_ values near zero or negative were obtained for several AP biomarkers while clearly non-negligible *S_T_* values were still obtained, meaning that *I*_K1_ acts largely in combination with other parameters. The same pattern was observed for *I*_Na_, *I*_Ks_, *I*_CaL_, *I*_NaK_, and *I*_NaCa_, for which *S*_1_ values close to zero or negative were often obtained even when their *S_T_* values were not (Fig. 6). The second-order interaction matrix confirmed that the strongest pairwise interaction by far is the one between *τ*_res_ and *N*_pores_ (the next-largest pair has *S*_2_ ≈ 0.08), which is consistent with the joint dominance of these two parameters in the total-order indices (Fig. 39 in Appendix S2.2). Among the ionic conductances, the largest interactions involved *I*_K1_, *I*_NaCa_, and *I*_pCa_, for which the highest pairwise *S*_2_ values were obtained both with each other and with *N*_pores_ and *τ*_res_ (Fig. 39 in Appendix S2.2). These results indicate that while *N*_pores_ and *τ*_res_ are the primary drivers, the biomarkers are mainly modulated by the conductances, particularly *I*_K1_, *I*_NaCa_, *I*_NaK_, and *I*_pCa_, through synergistic or antagonistic interactions with other parameters rather than through isolated effects.

Regarding the Sobol analysis for the HV biomarkers, the total-order and first-order indices of *τ*_res_ differed clearly. The conductances had no influence on the HV biomarkers. In the total-order indices *S_T_*, most of the influence came from *N*_pores_ (*S_T_* ≥ 0.92 for all three biomarkers). The second parameter was *τ*_res_. The characteristic pore resealing time was relevant for the AP baseline shift (*S_T_*= 0.12) and for the time of the calcium shift (*S_T_* = 0.21). The influence of *τ*_res_ on the calcium baseline shift was negligible (*S_T_* = 0.02) (Fig. 40 in Appendix S2.2). The first-order indices *S*_1_ also showed that most of the influence came from *N*_pores_ (*S*_1_ between 0.81 and 0.98). The influence of *τ*_res_ acted mainly through the interaction with *N*_pores_. For the AP baseline shift, the *S*_1_ of *τ*_res_ was close to zero. For the time of the calcium shift, the *S*_1_ of *τ*_res_ was about one third of the corresponding *S_T_* (Fig. 41 in Appendix S2.2).

#### Simulation coverage and parameter inference

The sensitivity analysis above was used to select the parameters to vary. A second, separate set of simulations was then generated to build a database for comparison with the *in vitro* data (see Simulation-based inference and phenotyping). This database contains 75,000 simulations that vary the selected parameters jointly. To assess whether the model could capture the experimentally observed behaviour, the ranges of the simulated biomarkers in this database were compared against the relative changes between post-pacing and pre-pacing measured *in vitro*, for the pooled *Control* and *Non-Electroporation* cells (Figs. 42 and 44) and for the *Electroporation* cells (Figs. 43 and 45). The corresponding figures are provided in Appendix S2.3.

For the *Electroporation* cells, the simulations fully covered the changes in APD_90_ and in time to peak. The AP amplitude was the exception: the experiments showed slightly larger increases than the simulations reached, although the gap was small. For the CT, the amplitude changes were fully covered, whereas the lowest baseline changes observed experimentally were only partly reached.

For the pooled *Control* and *Non-Electroporation* cells, coverage was less complete. The simulations reached neither the highest nor the lowest AP amplitude changes, nor the lowest values of APD_90_ and time to peak. For the CT, the amplitude changes were fully covered, but many cells showed a clear decrease in calcium baseline that the simulations did not reproduce, since the *in silico* baseline changes were mostly positive.

For the HV biomarkers (Fig. 46 in Appendix S2.3), the shift in calcium baseline was fully covered. The simulated range (0.16 to 3.94) contained the whole experimental range (0.17 to 1.21). The voltage baseline shift was covered at the lower end and in the central part. The largest experimental shifts (up to 0.80) exceeded the largest simulated shift (0.53). The time of the calcium shift had the same median *in vitro* and *in silico* (3 s). In some cells the calcium shift appeared later *in vitro* (up to 9 s) than any value in the simulated database (up to 6 s).

A principal component analysis (PCA) of the biomarker space provided a complementary view of coverage (Fig. 47 in Appendix S2.3). In the plane of the first two principal components (58% of the variance), every grid cell that contained *in vitro* cells also contained simulations. The simulations also occupied a large region with low PC2 values where almost no *in vitro* cells were found. In the plane of PC2 versus PC3 (36% of the variance), three grid cells contained *in vitro* cells but no simulations. These three cells lay at the edge of the *in vitro* distribution. Two of them were at strongly negative PC2 values and one was at high PC2 combined with negative PC3.

For each experimental cell, the five closest simulations were selected. For the pre-to-post biomarkers, the broad shape of the distributions of the matched simulations was similar to the *in vitro* distributions. The ranges overlapped substantially (Fig. 7). Some differences remained. The simulated CT amplitude exceeded the experimental range at both extremes. The simulated time to peak was shifted towards smaller values. The simulated AP amplitude was not as large as in the experiments. The simulated APD_90_ was not as prolonged as in the experiments. The simulated calcium baseline took higher values and did not produce the reductions observed in some experimental cells. For the three HV biomarkers (Δ*B_V,_*_HV_, Δ*B_Ca,_*_HV_ and *t_B,Ca_*), the matched simulations reproduced the lower and central part of the experimental distributions. The effect sizes for these biomarkers were small (Cliff’s *δ* between 0.14 and 0.23). The simulations did not reach the upper tail of the experimental values. The largest simulated values were about 0.53 for Δ*B_V,_*_HV_, 0.84 for Δ*B_Ca,_*_HV_ and 6 s for *t_B,Ca_*. The corresponding experimental values reached about 0.80, 1.2 and 9 s.

**Fig 7.**
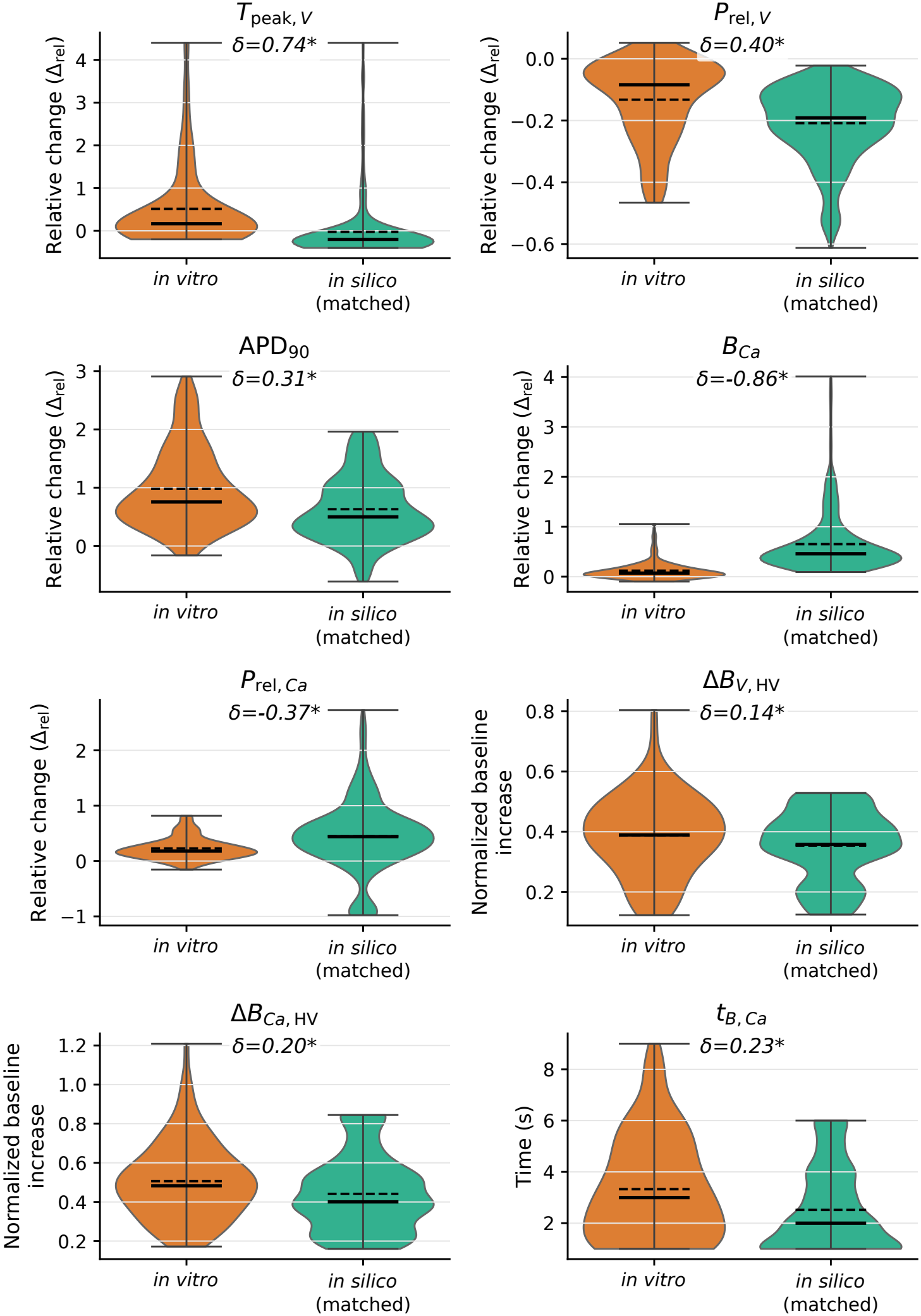
*In vitro* biomarkers of the Electroporation cells compared with their matched *in silico* simulations. Each panel shows the distribution of one biomarker in the 105 electroporated *in vitro* cells (orange) and in the simulations matched to them (green; the five closest simulations per cell). Relative changes (Δ_rel_) are shown for the voltage and calcium biomarkers, and the baseline shifts Δ*B_V,_*_HV_ and Δ*B_Ca,_*_HV_ and the transition time *t_B,Ca_* for the high-voltage phase. Solid and dashed horizontal lines mark the median and the mean. *δ* is Cliff’s delta between the *in vitro* and the *in silico* values: it is positive when *in vitro* values tend to be larger, and |*δ*| near 0 means the two distributions largely overlap. An asterisk marks a significant difference between the two distributions (two-sample Kolmogorov–Smirnov test, *p <* 0.05, not corrected for multiple comparisons).

The identifiability of the parameters is shown in Fig. 8, and the resulting parameter distributions are provided in Appendix S2.3 (Fig. 48). *N*_pores_ was the best identified parameter (posterior contraction 0.93, information gain 0.56 nats). *τ*_res_ and *I*_K1_ followed with a similar posterior contraction (0.55 and 0.53). The information gain was higher for *τ*_res_ than for *I*_K1_ (0.48 and 0.32 nats). *I*_Na_, *I*_CaL_ and *I*_NaCa_ were only weakly identified (posterior contraction between 0.13 and 0.18). *I*_NaK_ and *I*_pCa_ were poorly identified, with posterior distributions barely differing from the prior (posterior contraction 0.03). The posterior contraction and the information gain agreed on which parameters were more and less identifiable. They differed only in the order of the weakly identified parameters, where *I*_CaL_ had the highest information gain (0.14 nats) and *I*_Na_ the highest posterior contraction (0.18).

**Fig 8.**
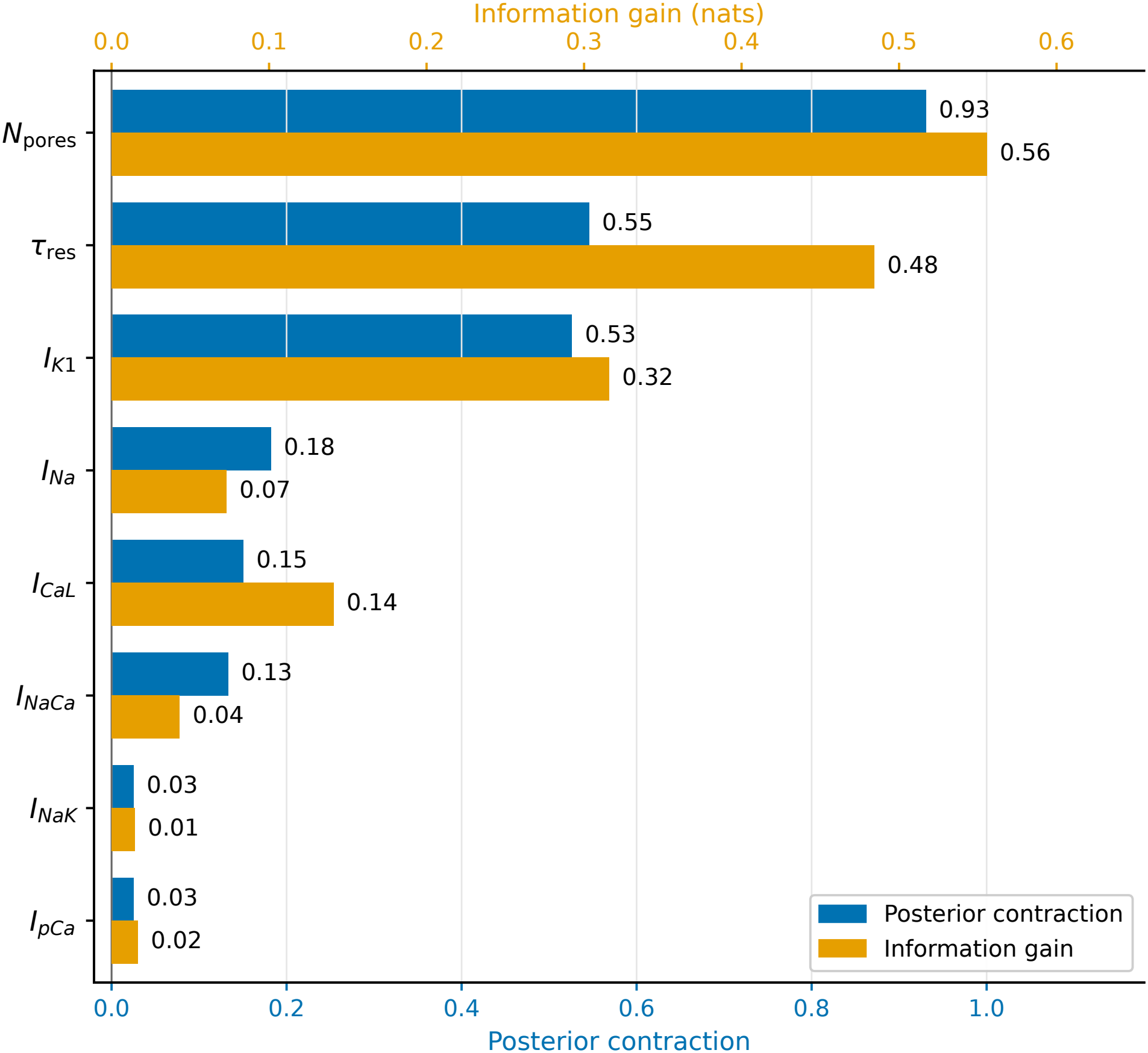
Blue bars (bottom axis) show the posterior contraction, 1 - Var_post_*/*Var_prior_. This measures how much the posterior *narrows* relative to the prior: 1 means tightly constrained, 0 means no narrowing. Orange bars (top axis) show the information gain, the Kullback-Leibler divergence from prior to posterior (nats) [48]. This measures how much the posterior *differs* from the prior in any way, including shifts or changes of shape that leave the variance almost unchanged.

Four electroporation phenotypes were identified by clustering the matched simulations in the space of the principal components of their biomarkers (Fig. 9). Phenotypes 1, 0 and 2 were ordered along the first principal component. Phenotype 3 was separated from the other three along the second principal component. Phenotypes 0 and 1 were the largest clusters (*n* = 204 and 189 match points). Phenotype 2 was smaller (*n* = 88) and phenotype 3 was the smallest (*n* = 44). The parameter footprints of the clusters are given in Table 15 (Appendix S2.4). Phenotype 1 had the lowest pore number (median *N*_pores_ = 3.7) and the mildest biomarker changes. Phenotype 0 had an intermediate pore number (median 7.3) and the lowest *I_K_*_1_ (median factor 0.54). Phenotype 2 had the highest pore number (median 26.1) and the strongest calcium overload after electroporation. Phenotype 3 had an intermediate pore number (median 8.3) and pronounced reductions in *I_Na_* (median factor 0.21) and *I_NaCa_* (median factor 0.31). In this phenotype the calcium transient after electroporation was almost abolished *in silico*. The representative simulation of each phenotype reproduced the direction of most changes in the AP biomarkers. The calcium changes were larger *in silico* than *in vitro* for phenotypes 2 and 3. The calcium baseline of phenotype 2 increased by 2.0 *in silico* and by 0.19 *in vitro*. The calcium transient of phenotype 3 was almost abolished *in silico* (relative change −0.96) but was preserved *in vitro* (+0.09). The shapes of the AP and the CT also differed from the averaged *in vitro* beats. These differences reflect noise, experimental differences and interspecies differences between the rat cardiomyocytes *in vitro* and the human atrial model *in silico* (Figs. 54 and 55 in Appendix S2.4). Across the population, the inferred conductances showed no strong dependence on pore number (Fig. 49, Tables 13 and 14 in Appendix S2.4). These four phenotypes were carried forward as the cellular substrates for the tissue simulations.

**Fig 9.**
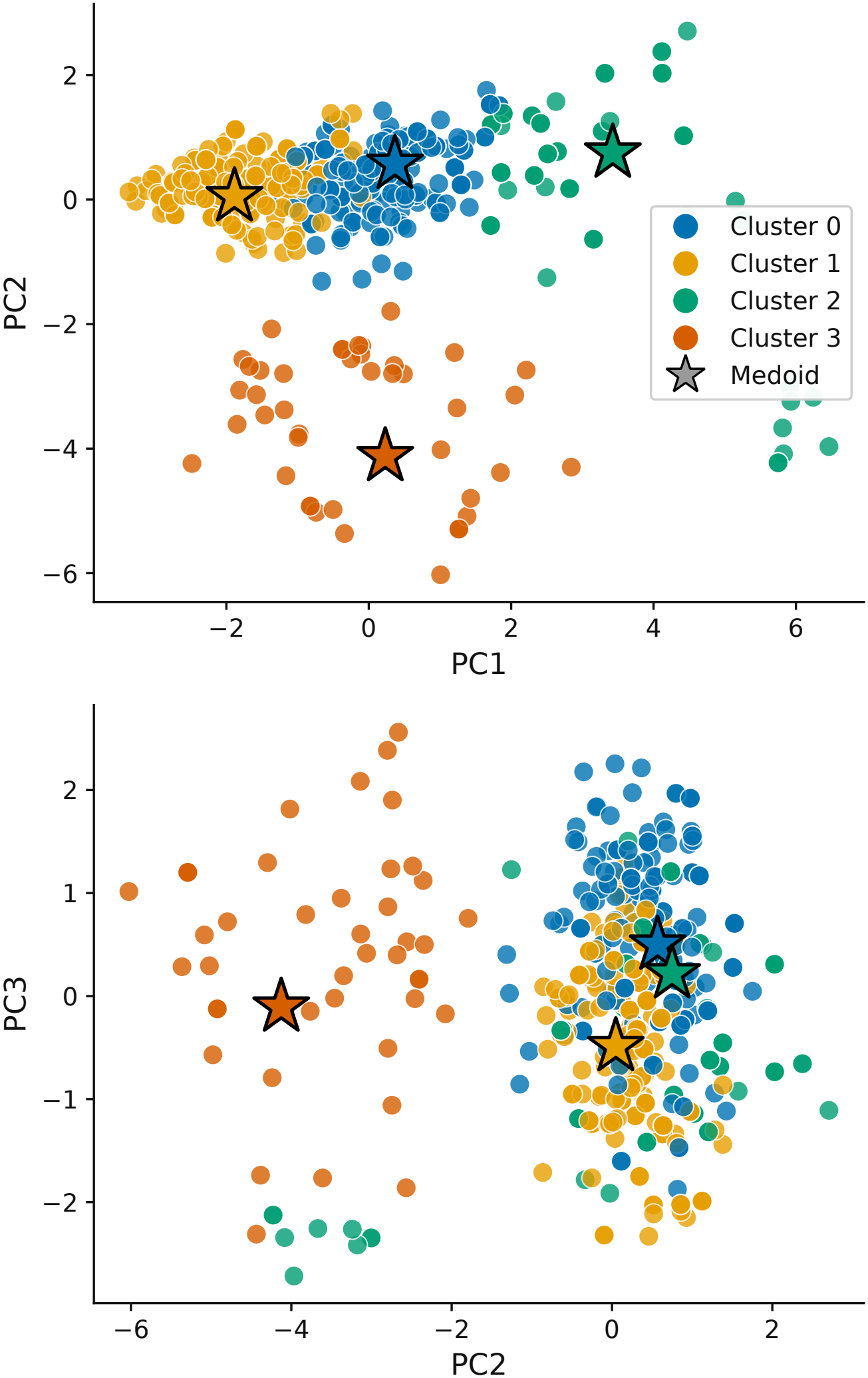
Phenotype clusters in the simulated biomarker space. Principal component analysis (PCA) of the eight significant biomarkers of the simulations matched to the electroporated *in vitro* cells (525 points: 105 cells × 5 closest simulations). The first three components explain 84.4 % of the variance. The points are grouped into four clusters (*K* = 4, clustering on the first three components) and colored by cluster. The top panel shows PC1 vs. PC2 and the bottom panel PC2 vs. PC3. Stars mark the medoid of each cluster, the simulation closest to its cluster center, which is the representative phenotype used for the example traces.

### In silico tissue simulations

The four phenotypes were carried into tissue simulations, in which a sustained rotor was subjected to an increasing number of pores. The outcome of each simulation was classified as rotor sustained, rotor terminated, single pass without reentry, quenched or depolarized block. Fig. 10 shows the outcome for each phenotype and pore number when the CV was not modified by electroporation (top) and when CV was modified as a function of the number of pores through gap junction impairment (bottom). Videos of one representative simulation for each outcome class of Fig. 10 (sustained, terminated, single pass, quenched and depolarized), showing the transmembrane voltage of the slab and at four probe locations after the pulse, are provided in S3.1 Appendix (Appendix S3.1).

**Fig 10.**
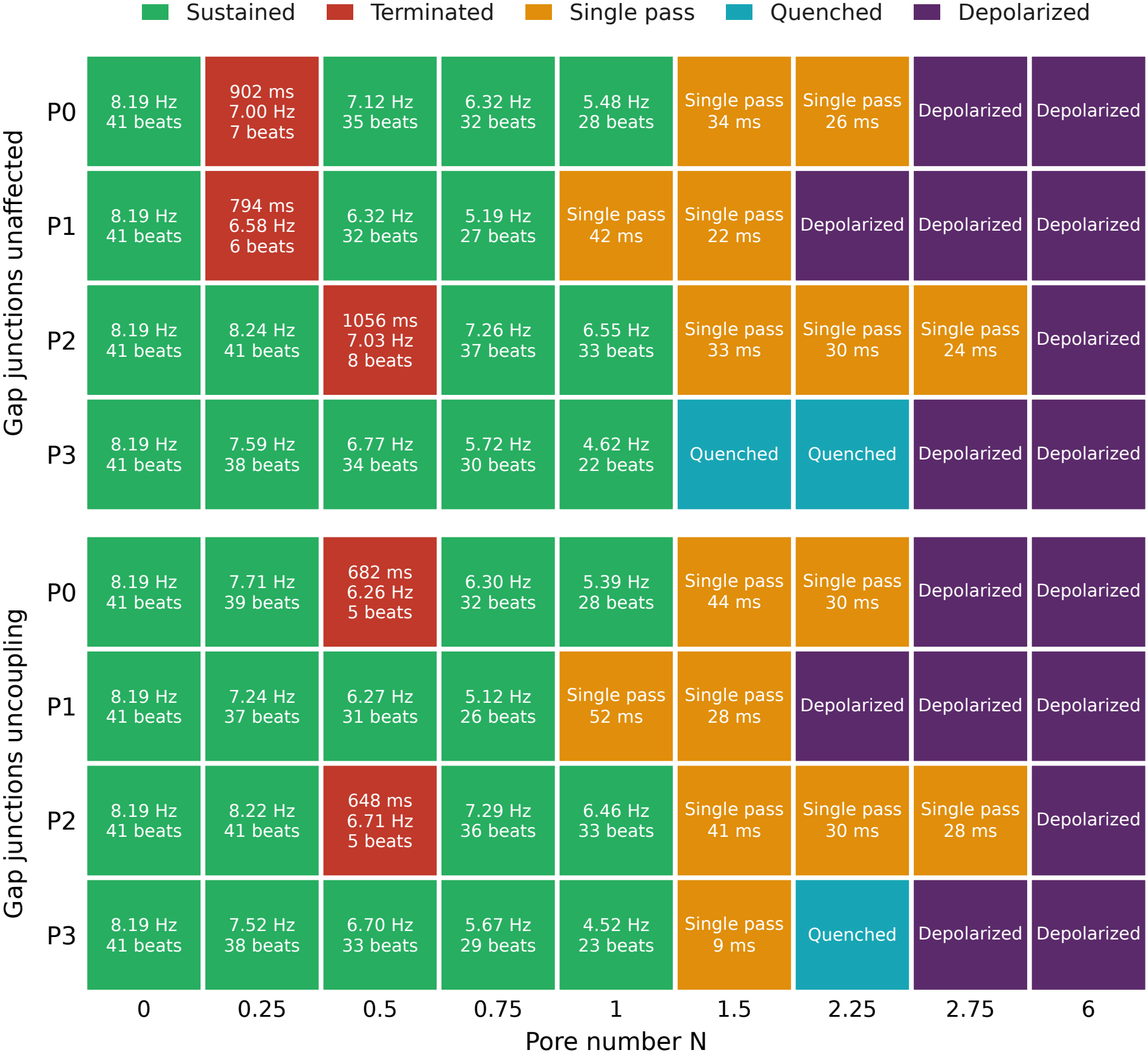
Outcome of the electroporation pulse applied to a sustained rotor, by phenotype (P0–P3, rows) and pore number *N* (columns). The model receives 8*N* pores in a single pulse. **Top:** gap junctional coupling, and thus conduction velocity, unchanged by electroporation. **Bottom:** conduction velocity reduced as a function of *N* through gap junction uncoupling. *Green (Sustained):* the rotor was still active at the end of the 5 s observation, cells show the dominant frequency and the largest number of activations at any node. *Red (Terminated):* the rotor ended after the pulse and the tissue repolarized, cells show the rotor lifetime, the dominant frequency and the number of activations. *Orange (Single pass):* the tissue was activated once after the pulse and no activation followed, cells show the time of that last activation. *Teal (Quenched):* the tissue repolarized and no activation followed the pulse. *Purple (Depolarized):* the tissue was held depolarized at the end of the observation, with more than half of the sampled nodes above - 40 mV and no upstrokes, so no activation was possible.

In the reference condition (Fig. 10, top), the effect of electroporation increased with the number of pores and followed three regimes. At low pore numbers, the rotor was sustained, but the DF decreased progressively with the number of pores, from 8.19 Hz in the control simulation to between 4.62 and 6.55 Hz at *N* = 1. Within this range, the rotor self-terminated at a single pore number in three phenotypes (*N* = 0.25 or 0.5), while it was sustained at the neighbouring pore numbers, so the trend was not strictly monotonic. At intermediate pore numbers, the rotor was reduced to a single pass without reentry, or was quenched in phenotype 3. At the highest pore numbers, all phenotypes ended in depolarized block, with no upstroke. This sequence was common to all phenotypes, but the pore numbers at which each regime began and ended depended on the phenotype.

Modifying CV as a function of the number of pores (Fig. 10, bottom) preserved the same overall sequence of sustained rotor, mixed behaviour, and block, and the pore numbers at which single pass and depolarized block began were unchanged. The outcomes at low and intermediate pore numbers changed, and the effect of gap junction impairment on the rotor was not uniform. In some combinations of phenotype and pore number, electroporation-mediated conduction slowing stabilized a rotor that would otherwise have self-terminated (phenotypes 0 and 1 at *N* = 0.25). In others, it terminated a rotor that was sustained in the reference condition (phenotype 0 at *N* = 0.5). Where the rotor was sustained in both conditions, conduction slowing changed the DF only slightly. The effect of gap junction impairment on arrhythmia termination therefore depended on the phenotype and on the number of pores.

## Discussion

Across all three phases of analysis, the *in vitro* electroporation experiments in rat CM produced a coherent picture, consistent with prior literature on reversible electroporation. Comparison of pre-pacing and post-pacing biomarkers showed that electroporation, rather than experimental handling or coverslip variability, drove the great majority of the observed changes in voltage and calcium handling. The HV phase analysis independently supports this picture: both the magnitude and the timing of the optical baseline transition scaled with the normalized applied voltage, and the visual classification scheme itself tracked the same underlying voltage dose, with class severity increasing monotonically with *V*_norm_. Together, these three analyses converge on the same conclusion from three angles: relative biomarker change, HV-phase transition dynamics, and visual class assignment all identify electroporation severity as scaling with the applied electric field.

### Persistent effects of electroporation on voltage and calcium handling

Pairwise comparisons of the biomarkers with a significant omnibus effect showed a consistent pattern: every significant contrast involved *Electroporation* compared against either *Control* or *Non-Electroporation*, while *Control* and *Non-Electroporation* never differed significantly from each other for any biomarker. This confirms that *Electroporation* itself, not experimental handling or coverslip variability, was the primary driver of the observed biomarker changes, and that the Non-*Electroporation* group is statistically indistinguishable from *Control* across every biomarker tested.

*Electroporation* induced statistically significant changes in both voltage and calcium handling. On the voltage side, APD_90_ was prolonged, indicating a reduction in repolarization reserve, potentially reflecting altered function of key repolarizing currents [21, 49, 50]. The time-to-peak, in contrast, points to a reduction in the sodium current, which slows the AP upstroke. Relative peak amplitude (*P*_rel*,V*_) was reduced against both *Control* and *Non-Electroporation*, consistent with reduced sodium channel availability, potentially resulting from electroporation-induced perturbation of channel conformation [20]. On the calcium side, both diastolic (baseline) calcium and peak amplitude were elevated. This is consistent with previous studies showing that electroporation of cardiac myocytes produces rapid Ca^2+^ influx and can result in sustained elevation of intracellular calcium following the electrical stimulus [19]. The initial calcium increase is most likely related to transient membrane permeabilization, although our data cannot establish whether elevated calcium at 1 min results from persistent residual pores or from secondary alterations in intracellular calcium cycling. Increased calcium availability could promote greater SR loading, potentially explaining the increased CT amplitude [51, 52]. The absence of significant changes in the remaining calcium biomarkers suggests that the rapid kinetics of calcium release and uptake may remain relatively preserved or compensated. Overall, these findings are consistent with the established concept that sublethal electroporation can produce reversible membrane permeabilization accompanied by transient or persistent disturbances in calcium homeostasis, depending on the extent of membrane damage and electrical exposure [19].

The apparent absence of a baseline *V_m_* shift in the *in vitro* post-pacing phase should not be interpreted as evidence that electroporation does not induce acute depolarization. Relative changes in biomarkers between pre-pacing and post-pacing measurements were assessed only in cells that recovered excitability during the post-pacing recording. Consequently, many electroporated cells, particularly class F cells that remained depolarized and non-excitable, were excluded from the analysis. The preserved baseline voltage in the analyzed population therefore reflects a recovery or survival bias rather than the absence of acute membrane depolarization. This distinction matters for interpreting the persistent phenotype, since the cells included in the quantitative analysis represent the subset that retained sufficient membrane integrity and excitability after electroporation.

### Dose dependence of high-voltage phase dynamics

Within the HV phase itself, the relationship between *V*_norm_ and transition dynamics was more informative for baseline-related metrics than for frequency-related ones. Both the magnitude and, for calcium, the timing of the baseline transition correlated significantly with *V*_norm_. By contrast, neither peak count nor frequency transition timing reached significance for either dye. This asymmetry is most plausibly a matter of statistical power rather than a true absence of a relationship. Notably, every one of the eight relationships tested pointed in the same direction, whether or not it reached significance: higher *V*_norm_ was associated with a larger magnitude of change and with that change occurring earlier, consistent with a compensatory response that fails progressively faster as the electric field strengthens. Even so, every one of these relationships was modest in magnitude (|*ρ*| ≤ 0.25), leaving most of the variance in transition dynamics unexplained by voltage alone. This points to substantial cell-to-cell variability in intrinsic susceptibility to a given electric field, a factor *V*_norm_ cannot capture.

### Mechanistic insights from the *in silico* model

The *in silico* single-cell model reproduced several of the qualitative hallmarks of the *in vitro Electroporation* phenotype, and did so through an explicit, testable mechanism rather than by construction. Sweeping the number of pores produced calcium oscillations qualitatively similar to those observed experimentally, together with baseline shifts in both the AP and the CT that scaled with pore number, mirroring the *in vitro* finding that baseline shift magnitude increased with *V*_norm_ for both signals. In the post-pacing state, the model recovered the same directional signature identified in the group comparison: a reduced AP amplitude alongside an elevated calcium baseline and peak. That the model reproduces this specific combination of changes from a small, mechanistically interpretable parameter set is a stronger form of validation than reproducing any single biomarker in isolation, since the combination itself was not imposed but emerged from the pore-formation and resealing. The characteristics of the calcium oscillations could be better constrained in future work that infers the parameters of the SR calcium overload mechanism.

Among the ion channels, *I*_K1_ was consistently the most implicated: its OAT influence grew markedly once electroporation was introduced, and in the global sensitivity analysis it combined a near-zero or negative first-order index with a more substantial total-order index across several AP biomarkers. This pattern indicates that *I*_K1_’s contribution is expressed almost entirely through interaction with the *Electroporation* parameters rather than as an independent effect, so that its damage matters only, or mostly, in the presence of pore formation and the ongoing resealing process. Critically, this was not a property unique to *I*_K1_: the same near-zero-*S*_1_, non-negligible-*S_T_* pattern was observed for *I*_Na_, *I*_Kr_, *I*_Ks_, *I*_CaL_, and *I*_NaK_, and the dominant pairwise interaction in the entire second-order matrix was between *N*_pores_ and *τ*_res_ themselves (*S*_2_ ≈ 0.24). Taken together, these results suggest that channel damage does not act as an independent driver of the post-electroporation phenotype but rather modulates it conditionally on electroporation dose and resealing kinetics, a mechanistic picture in which *I*_K1_ is the most prominent, but not the only, implicated channel, and in which the joint action of pore density, resealing time, and channel state together determines the resulting biomarker changes rather than any one factor acting alone.

### Implications for reentry at the tissue level

The dependence of the effect of electroporation in tissue level reentry on the phenotype shows that the number of pores alone does not define the severity of electroporation. The same pore number led to different outcomes in different phenotypes, so the pore number at which a rotor is lost cannot be transferred from one phenotype to another. The intermediate range of pore numbers is of particular interest, because electroporation there impairs the tissue without abolishing excitability. Such partial impairment can destabilise the rotor and lead to its termination, but it can also leave the rotor intact or allow it to be sustained, so moderate electroporation should not be regarded as protective. A reduced conduction velocity acts on the rotor through competing mechanisms. On the one hand, it shortens the wavelength, the product of conduction velocity and refractory period, and thereby reduces the tissue size required to accommodate a reentrant circuit, which favors maintenance of the arrhythmia. On the other hand, slower conduction can lead to propagation failure and terminate a rotor that would otherwise have continued. Which of these mechanisms dominates depends on the phenotype and on the number of pores, which explains why gap junction impairment promoted termination in some cases and prevented it in others.

### Strengths and experimental limitations

These findings are supported by several methodological strengths, including simultaneous voltage and calcium recordings, which provide an integrated assessment of excitation contraction coupling. Batch effects were rigorously tested and adjusted, and biomarkers used for HV phase classification were excluded from post-pacing comparisons to ensure that persistent changes remained independent of the selection criteria. Nevertheless, the study has several limitations. Data were obtained exclusively from female rats, limiting generalizability, and fixed pacing frequencies precluded restitution analysis. Furthermore, FluoVolt phototoxicity limits the total recording time: repeated imaging at later time points after HV stimulation, induces early afterdepolarizations and oscillations caused by the dye itself, preventing assessment of longer-term recovery of voltage homeostasis. Future work should therefore extend the observation window, obtain restitution curves, and combine calcium imaging with approaches capable of inferring voltage from calcium signals, including machine learning methods. This would allow determination of whether the phenotype observed at 1 min represents a transient recovery state or a more persistent consequence of electroporation.

### Limitations of the *in silico* model

Several further limitations arise from the use of a human atrial membrane model (Courtemanche et al.) to interpret rat *in vitro* data. The *in silico* AP is shorter than the typical human atrial AP, reflecting the AF-remodeled parameterization used here, but it is not as short as a native rat ventricular AP, and for entirely different reasons: Rat repolarization is dominated by large transient outward and slowly inactivating delayed-rectifier currents (*I_to_* and *I_K,slow_*), with little contribution from *I_Kr_* and *I_Ks_*, whereas the human-derived model includes *I_to_* and *I_Kur_* at human densities and relies on *I_Kr_* and *I_Ks_* [34, 53]. While the pore formation and resealing mechanisms tested here are, in principle, species-independent biophysical processes and can reasonably be expected to generalise, the specific ionic consequences captured by the model should not be assumed to transfer directly to rat, or indeed to human, tissue *in vitro* or *in vivo*. This caveat is particularly important for calcium handling, where interspecies differences in expression and kinetics of the relevant transporters are well documented and are not represented in the present model [54].

A related, more specific limitation concerns calcium-induced calcium release (CICR). Calcium entering the cytosol through the electroporation pores is explicitly represented in the model and does raise cytosolic calcium directly, so pore-mediated calcium loading itself is included in the simulations. What is not captured is a direct pathway from this elevated cytosolic calcium to ryanodine receptor gating. In the Courtemanche formulation, ryanodine receptor release is triggered as a function of the L-type calcium current and the sodium calcium exchanger, which together act as a surrogate for the localized, dyadic-space calcium signal that would normally drive CICR in a model with an explicit junctional subspace. Because the Courtemanche model does not include such a subspace, bulk cytosolic calcium raised by pore-mediated entry cannot itself directly trigger additional ryanodine-receptor-mediated release the way it plausibly would in a real cell with intact dyadic coupling. The simulated CT increase for a given pore count should therefore be interpreted as a lower bound driven by the L-type/exchanger-mediated pathway alone, a limitation of how ryanodine receptor triggering is represented in this model rather than of the electroporation mechanism itself, which does correctly incorporate pore-mediated calcium entry into the cytosol.

A complementary mechanism for the calcium oscillations observed in the pore sweeps is available through CSQN saturation-dependent SR release, a feature incorporated in this variant of the Courtemanche model that permits spontaneous release once SR calcium content exceeds a saturation threshold for CSQN buffering, independent of the L-type/exchanger-mediated trigger described above. Because pore-mediated calcium entering the cytosol is taken up into the SR via SERCA, sustained pore-mediated entry can raise SR calcium content toward this saturation threshold, providing an indirect pathway through which electroporation can promote oscillatory release even without a direct cytosolic-calcium-to-ryanodine-receptor trigger. This mechanism, enabled by the same model feature that allows pore-mediated calcium entry to be represented at all, offers a plausible candidate explanation for the oscillations observed here and would be a natural target for more detailed investigation in future work.

The increase in AP amplitude observed *in vitro* also warrants a mechanistic caveat rather than a direct model comparison. Part of the apparent amplitude increase seen experimentally may reflect a change in FluoVolt dye signal associated with artifacts, rather than a genuine increase in peak depolarization. FluoVolt is prone to several artifacts, including photodamage, detachment, and dye-induced morphological changes during staining [55, 56]. In the *in silico* model, by contrast, once pore-mediated conductance overwhelms the cell’s remaining capacity to sustain a polarised resting state, the expected behaviour is not an amplitude increase but a collapse of the AP toward a depolarized baseline, governed by whatever ionic mechanisms remain functionally intact. These two phenomena, an apparent amplitude increase in the recorded signal and a depolarization-driven collapse toward baseline in the model, are not necessarily describing the same underlying process, and this distinction should be kept in mind when comparing the two amplitude trends directly.

Finally, several modeling choices limit how directly the electroporation process itself was represented. The number of pores was provided as an explicit, prescribed parameter rather than emerging from an underlying electric-field model, and the pacing stimulus was applied independently and identically at every pulse, decoupled from any field-dependent effect on pore formation or resealing. This prescribed pore number was also low. Direct imaging of individual electropores in cells shows that only a small number of discrete pores persist after the pulse has ended, and that these pores remain stable for over a minute with no voltage applied [57]. The term *pore* should be read as a modeling abstraction rather than as a literal count of membrane openings. Each pore stands for a contribution to a nonselective leak current. In real cells, this leak can arise from various membrane defects after the electric pulse, such as aqueous pores in the lipid bilayer, lipid disruptions due to oxidative damage or damaged membrane proteins. The model computes the current through one average pore and multiplies this current by *N*_pores_. Because the pore radius was held constant, the leak current was modulated by the number of pores alone. The number of pores was therefore allowed to take non-integer values, so that a given leak current could be represented when the corresponding integer pore number would have been too coarse. *N*_pores_ is thus best understood as a scaling factor of the total leak current [58]. Future work should incorporate an explicit representation of the applied electric field and its direct effect on pore formation and evolution, rather than treating pore number as a free parameter [36]. Further studies should also clarify how electroporation affects gap junctions, as the uncoupling implemented here was based on a single study in non-excitable epithelial cells, whereas another study in genetically engineered excitable cells suggested that electroporation can occur at lower electric field strengths than gap junction inhibition [24, 59]. More detailed representations of calcium handling, together with a species-matched (rat) *in silico* model, would further help validate the mechanisms proposed here and clarify which aspects of the observed phenotype are conserved across species and which are specific to the experimental preparation used in this study.

## Conclusions

This work introduces a multiscale computational model of electroporation in CMs, calibrated against *in vitro* rat CM data. The model reproduced the central changes observed experimentally following electroporation and specifically the model was used to test four new mechanistic hypotheses now open to direct experimental testing. First, overload of the calcium buffer mediated by CSQN in the SR provides a feasible explanation for the intracellular calcium oscillations seen as the number of pores increases. Second, ion channel damage shapes changes that are mostly driven by the leak current, and among the damaged currents, *I*_K1_ appears to be specifically responsible for the electroporation-related changes. Third, conduction slowing caused by a direct or indirect effect of electroporation on gap junctions has a complex interplay with anti- and proarrhythmic effects, and the outcome depends on the electroporation dose. Fourth, population variability shifts the threshold levels of electroporation required to transition between activation patterns. The outcome of reversible electroporation was found to depend jointly on electroporation dose and on the underlying channel damage phenotype, such that the same intervention can either terminate arrhythmia or act proarrhythmically depending on this combination. Further refinement of the model will be required to improve the accuracy of the insights and hypotheses it generates. Nevertheless, these results establish a mechanistic, testable framework for guiding the design of safer and more effective electroporation-based cardioversion strategies.

CM: cardiomyocyte
AP: action potential
APD: action potential duration
CT: calcium transient
CV: conduction velocity
SBI: simulation-based inference
HV: high voltage
AF: atrial fibrillation
SR: sarcoplasmic reticulum
CICR: calcium-induced calcium release
CSQN: calsequestrin
GHK: Goldman–Hodgkin–Katz
OAT: one-at-a-time
DF: dominant frequency
POM: population of models
FDR: false discovery rate
BCL: basic cycle length
ABC: approximate Bayesian computation
JSR: junctional sarcoplasmic reticulum
SERCA: sarco/endoplasmic reticulum Ca^2+^-ATPase

## Acknowledgments

We thank our colleagues and students at the Laboratory of Biocybernetics (LBK), University of Ljubljana, Faculty of Electrical Engineering and the Institute of Biomedical Engineering (IBT), Karlsruhe Institute of Technology (KIT), for helpful discussions. We thank Ben Rose for his contributions to the early stages of the project and for helping us develop an initial understanding of the problem. We also thank the openCARP community for developing and maintaining the simulation framework.

## Author Contributions

**Conceptualization:** CBE, AL, LRM, DM. **Data curation:** CBE, TT, VJ. **Formal analysis:** CBE, TT, VJ. **Funding acquisition:** AL, LRM, DM. **Investigation:** CBE, TT, VJ. **Methodology:** CBE, AL, HG, LRM. **Project administration:** CBE, AL, LRM. **Resources:** DM, LRM, AL. **Software:** CBE, TT, ML, HG, LRM. **Supervision:** AL, LRM, DM. **Validation:** CBE, ML, AL. **Visualization:** CBE. **Writing – original draft:** CBE. **Writing – review & editing:** CBE, TT, ML, HG, VJ, DM, AL, LRM.

## Data Availability

The per-cell biomarker tables from which all results of this study are computed are archived on Zenodo [60] (https://doi.org/10.5281/zenodo.24294147, folder data/seed/in_vitro_cells/).

## Code Availability

The code used for this article is archived on Zenodo [60] (version v1.0, https://doi.org/10.5281/zenodo.24294147). The same version is the tag cardioversion-paper-release of the repository at https://gitlab.kit.edu/kit/ibt-public/cardioversion_multiscale, where development continues. The README lists how to reproduce each figure and table.

## Supporting information

**S1 Text. Supplementary methods, results and video descriptions.** *In vitro* protocols, signal processing and statistics (Appendix S1.1–S1.5); equations, parameters, sensitivity analyses, inference and phenotype characterization of the *in silico* single-cell model (Appendix S2.1–S2.4); and description of the supporting videos (Appendix S3.1).

**S1 Video. Reference tissue simulation without pores.** *N* = 0, control conduction velocity. The rotor keeps rotating at 8.19 Hz. Layout and settings of all videos are described in Appendix S3.1 of S1 Text.

**S2 Video. Sustained rotor.** Phenotype 0, *N* = 0.5, control conduction velocity.

**S3 Video. Terminated rotor.** Phenotype 0, *N* = 0.5, reduced conduction velocity.

**S4 Video. Single pass.** Phenotype 0, *N* = 1.5, reduced conduction velocity.

**S5 Video. Quenched.** Phenotype 3, *N* = 1.5, control conduction velocity.

**S6 Video. Depolarized.** Phenotype 1, *N* = 6, reduced conduction velocity.

